# A Defined Serum-free Production Medium Enhances Lentiviral Vector Activity and VLP Delivery

**DOI:** 10.64898/2026.12.15.774354

**Authors:** Shota Homma, Carsten T. Charlesworth, Raneem Elkhamisy, Allison Dear, Jinyu Zhang, Fabian P. Suchy, Dongwan Kim, Tze-Kai Tan, Keene Lee, Danwei Wu, Yoshia Okamoto, Hiromitsu Nakauchi, Joydeep Bhadury

## Abstract

Lentiviral vectors and murine leukemia virus-based virus-like particles (VLPs) share assembly mechanisms and producer-cell environments, yet the applicability of existing, often proprietary serum-free media to adherent workflows and to genome-editing VLPs remains untested. Comparing VLP delivery of Cre recombinase and adenine base editor 8 (ABE8) revealed a cargo-dependent bottleneck: at matched Gag input, particles delivered Cre to 99% of recipient cells but achieved 0.13% ABE8 editing, a gap persisting across a hundredfold dose range. LVCTM3, a chemically defined serum-free collection medium built from individually sourced reagents for adherent HEK293T workflows, increased functional lentiviral output 3.6-fold and raised reporter delivery into primary mouse hematopoietic stem and progenitor cells from 6.4% to 21.8% without loss of viability or immunophenotype. Combining LVCTM3 with cargo and workflow optimizations increased ABE8 editing 330-fold, to above 40%. Because both platforms are assembled in the same producer cells, collection-medium improvements carry from lentiviral vectors to genome-editing VLPs.

**Highlights:**

- LVCTM3 is a defined serum-free collection medium made from catalogue reagents.
- It raises functional lentiviral output 3.6-fold in adherent HEK293T workflows.
- Gag particles deliver Cre to 99% of cells but only edit 0.13% with ABE8.
- Medium plus cargo and workflow optimization raises ABE8 editing 330-fold.

**eTOC blurb:** Homma and Charlesworth et al. develop LVCTM3, a defined serum-free collection medium for adherent HEK293T cells. The medium improves lentiviral delivery to primary mouse hematopoietic stem and progenitor cells and, with cargo engineering and workflow optimization, enhances base-editor delivery by virus-like particles.

## INTRODUCTION

Retroviral particles are central to both stable gene transfer and transient genome editing. Integrating lentiviral vectors underpin clinical gene therapy for hematopoietic disorders and remain standard vehicles for engineering hematopoietic stem and progenitor cells (HSPCs), T cells, and other primary and established cell types *ex vivo*^1–3^. More recently, the same Gag-driven assembly machinery has been adapted to build non-integrating virus-like particles (VLPs). These deliver pre-assembled protein and ribonucleoprotein cargos, including Cre recombinase, Cas nucleases, base editors, and prime editors^4–8^. Because VLPs deliver pre-formed cargo rather than a transferable genome, their activity is transient, limiting prolonged exposure to genome-editing machinery.

Both modalities are commonly produced in research laboratories through transient transfection of adherent HEK293T cells, followed by supernatant collection, purification, and concentration when required^9–12^. Conventional serum-containing media introduce variability through undefined components and lot-to-lot differences. Serum also contributes extracellular vesicles, bovine proteins, and RNAs that can co-purify with retroviral particles during concentration^13–16^. These contaminants are relevant when concentrated preparations are applied to sensitive primary cells, including HSPCs, for which serum-derived impurities have been associated with impaired *ex vivo* maintenance^17^.

Cargo properties also govern the functional performance of Gag-derived VLPs. Retroviral VLP platforms deliver diverse protein and genome-editing cargos^4–8^, but efficient delivery of one cargo does not predict comparable activity with another. Cre recombinase and the adenine base editor ABE8 differ in both size and functional requirements: Cre-mediated recombination requires only delivery of an active recombinase, whereas ABE8-mediated editing also depends on guide RNA availability and assembly of a functional editing complex^7,8,18^. Although high editing efficiencies have been achieved with optimized producer-cell engineering, reported editing efficiencies alone do not convey the producer-cell input required to achieve them^19,20^, a practical constraint at laboratory scale.

In addition, chemically defined serum-free media enable precise control over medium composition while reducing serum-derived impurities in vector preparations. Commercial serum-free production media and specialized production systems are available, but a formulation assembled from individually sourced, commercially available components allows each component to be substituted, omitted, or adjusted independently, and requires no change to standard adherent HEK293T workflows. Such a formulation provides a means to systematically optimize the producer-cell environment and investigate whether the resulting improvements in functional output extend across different retroviral delivery platforms.

We therefore asked whether optimizing the shared production environment improves functional performance for both conventional lentiviral vectors and engineered VLPs (eVLPs). We first compared Gag-derived VLPs carrying Cre recombinase or ABE8 in particles produced in serum-containing medium and found a pronounced difference in functional activity. We then developed Lentivirus Collection Medium 3 (LVCTM3), a chemically defined serum-free collection medium assembled from individually sourced components for adherent HEK293T workflows, which builds upon our previous serum-containing LVCTM2^21^ and removes serum altogether. We tested its effect on lentiviral transduction in reporter cells and primary mouse HSPCs, then applied it to ABE8 eVLP production, where it increased editing; cargo engineering and workflow optimization increased it further. Production-medium optimization therefore improves functional performance across both delivery systems.

## RESULTS

### Gag-mediated VLPs deliver Cre efficiently but not ABE8

Gag-derived VLPs are assembled using the same retroviral structural machinery and producer-cell framework as lentiviral vectors, but deliver pre-formed molecular cargo rather than a packageable vector genome. To determine whether Gag-mediated particles support functional delivery of cargos with different sizes and complexities, we compared Cre recombinase with the substantially larger ABE8 base-editing system using VLPs produced in heat-inactivated fetal bovine serum (HI-FBS) containing medium with PEI-MAX^22^, a deacylated linear PEI that outperforms the 25 kDa linear form in HEK293 cells. Cre activity was measured using the Ai14 loxP reporter system^23^, in which Cre-mediated recombination activates tdTomato expression. ABE8 activity was measured using the Tryptophan Restoration by Editing Elements (TREE) reporter^24^, in which adenine base editing converts a premature stop codon to a tryptophan codon and activates tdTomato expression (Fig. 1A). Both reporter systems were validated against allele-level quantification by droplet digital PCR (ddPCR), which correlated closely with the flow-cytometric readouts for Cre and ABE8 (Fig. 1B; Table S1, sheet S1A), supporting reporter-positive frequency as a quantitative measure of functional recombination and editing.

**Figure 1.**
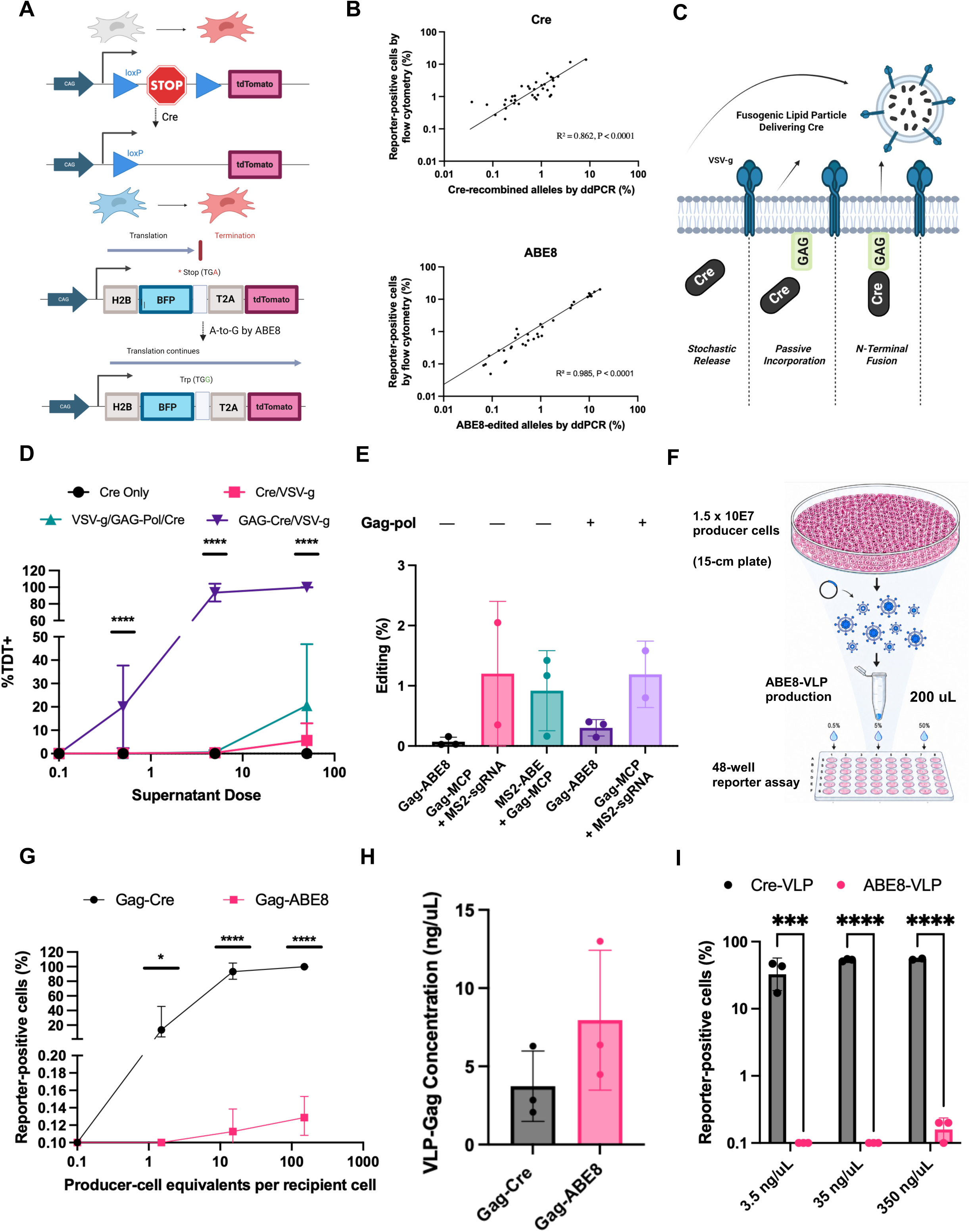
Gag-mediated VLPs support efficient Cre delivery but reveal cargo-dependent limitations for ABE8 base editor delivery. **(A)** Fluorescent reporter systems used to quantify Cre-mediated recombination and ABE8-mediated base editing. Cre activity was measured in LoxP-tdTomato reporter cells (Ai14), in which recombination activates tdTomato expression; ABE8 activity was measured in Tryptophan Restoration by Editing Elements (TREE) reporter cells, in which adenine base editing converts a premature stop codon to a tryptophan codon and activates tdTomato expression. **(B)** Validation of the Cre and ABE8 reporter systems by comparing the percentages of tdTomato-positive Ai14 reporter cells and tdTomato-positive TREE reporter cells measured by flow cytometry with the corresponding frequencies of recombined or edited alleles quantified by ddPCR, respectively. Each data point represents a paired flow cytometry and ddPCR measurement (n = 9 per condition, except for the 100 and 250 ng ABE8 conditions, where n = 8). Log-log linear regression is shown for each reporter (Cre, R² = 0.862, slope 0.914 [95% CI 0.804-1.033], P < 0.0001, df = 43; ABE8, R² = 0.987, slope 0.916 [95% CI 0.852-0.987], P < 0.0001, df = 41). **(C)** Schematic overview of Gag-mediated VLP cargo-loading strategies evaluated in this study, including stochastic cargo incorporation, passive incorporation in the presence of Gag-Pol and direct N-terminal Gag fusion. **(D)** Comparison of Cre cargo-loading configurations across increasing doses of VLP-containing supernatant. Recombination was quantified as the percentage of tdTomato-positive LoxP-tdTomato (Ai14) reporter cells. Statistical significance was assessed by ordinary two-way ANOVA followed by Dunnett’s multiple-comparisons test (four families, three comparisons per family), using GAG-Cre/VSV-g as the reference condition within each dose. GAG-Cre/VSV-g gave significantly higher recombination than all three alternative configurations at 0.5% (adjusted P = 0.0199-0.0209), 5% (P < 0.0001) and 50% (P < 0.0001), with no significant differences at 0.1%. **(E)** Comparison of ABE8-VLP cargo-loading architectures incorporating direct Gag-ABE8 fusion, MCP-MS2 recruitment, MS2-tagged ABE8 with Gag-MCP, and the indicated conditions with or without Gag-Pol. Editing was quantified as the percentage of tdTomato-positive TREE reporter cells. Statistical significance was assessed by ordinary one-way ANOVA followed by Šídák’s multiple-comparisons test for five prespecified pairwise comparisons; no comparison reached significance (adjusted P = 0.285 to >0.9999). n = 2 for both Gag-MCP + MS2-sgRNA conditions. **(F)** Schematic of the ABE8-VLP production and concentration workflow. VLPs were produced from 1.5 × 10^7 producer cells in a 15 cm dish, concentrated to approximately 200 µL, and applied to TREE reporter cells in a 48-well assay format. **(G)** Functional comparison of Cre-VLP and ABE8-VLP delivery across increasing producer-cell equivalents per recipient cell. Functional delivery was quantified by flow cytometry as the percentage of tdTomato-positive Ai14 reporter cells for Cre and tdTomato-positive TREE reporter cells for ABE8. The GAG-Cre/VSV-g data shown in this panel are the same measurements presented in (D), re-expressed as producer-cell equivalents per recipient cell rather than as a percentage of supernatant. Zero values were plotted as 0.1% to enable visualization on a logarithmic scale. Statistical significance was assessed by ordinary two-way ANOVA followed by Šídák’s multiple-comparisons test comparing Cre-VLP and ABE8-VLP within each dose (adjusted P = 0.0166 at 1.5 and P < 0.0001 at 15 and 150 producer-cell equivalents). **(H)** Quantification of VLP-associated Gag protein in Gag-Cre and Gag-ABE8 preparations by MuLV p30 capsid antigen ELISA, measured to assess particle production prior to Gag-normalized functional comparisons. Statistical significance was assessed using a two-tailed unpaired Welch’s t test (t = 1.46, df = 2.95, P = 0.2418). **(I)** Functional comparison of Cre-VLP and ABE8-VLP delivery at matched Gag-normalized particle inputs of 3.5, 35 and 350 ng/µL. Functional delivery was quantified by flow cytometry as the percentage of tdTomato-positive Ai14 reporter cells for Cre and tdTomato-positive TREE reporter cells for ABE8. Zero values were plotted as 0.1% to enable visualization on a logarithmic scale. Statistical significance was assessed by ordinary two-way ANOVA followed by Šídák’s multiple-comparisons test comparing Cre-VLP and ABE8-VLP within each dose (adjusted P = 0.0002 at 3.5 ng/µL; P < 0.0001 at 35 and 350 ng/µL). n = 2 for Cre-VLP at 350 ng/µL. Data represent mean ± SD from three independent biological replicates (n = 3) unless otherwise indicated. Individual points denote biological replicates. ns, not significant; *P < 0.05; ***P < 0.001; ****P < 0.0001. See also Figure S1, S3 and Table S1.

We next evaluated four Cre cargo-loading configurations (Fig. 1C): unfused Cre alone (Cre Only), unfused Cre co-expressed with VSV-G (Cre/VSV-g), unfused Cre co-expressed with VSV-G and Gag-Pol (VSV-g/GAG-Pol/Cre), and direct N-terminal Gag-Cre fusion^5^ with VSV-G (GAG-Cre/VSV-g). Among these configurations, direct Gag-Cre fusion was the most effective, producing a strong dose-dependent increase in reporter activation and reaching 99% tdTomato-positive cells at the highest supernatant input. In contrast, Cre Only and Cre/VSV-g showed limited reporter activation, reaching only 0.02% and 5.6%, respectively, at the highest supernatant input, while VSV-g/GAG-Pol/Cre produced 20.5% reporter activation at this input. By comparison, GAG-Cre/VSV-g achieved 93.6% and 99.9% reporter activation at supernatant inputs of 5% and 50%, respectively. These results established that direct Gag-mediated cargo incorporation enables efficient functional Cre delivery (Fig. 1D; Table S1, sheet S1B).

Cargo-loading architectures were then evaluated for ABE8, including direct Gag-ABE8 fusion, MCP-MS2-mediated recruitment using Gag-MCP and MS2-tagged sgRNA, MS2-tagged ABE8 with Gag-MCP, and the corresponding conditions incorporating Gag-Pol. All remained below 2.1% editing (Fig. 1E; Table S1, sheet S1C), more than an order of magnitude below the corresponding Cre configuration. Because both cargos were delivered by particles produced in parallel from the same producer cells, the difference is not explained by the medium, pseudotype, or loading architecture used for the two cargos.

To compare the two cargos on a common scale, concentrated preparations were generated from approximately 1.5 × 10^7 producer cells and applied to reporter cells across a dose range expressed as producer-cell equivalents per recipient cell (Fig. 1F). Cre-VLPs produced robust dose-dependent reporter activation and reached approximately 99% reporter-positive cells, whereas ABE8-VLPs remained below 0.2% across the same input range (Fig. 1G; Table S1, sheet S1D), a difference of more than two orders of magnitude at the higher inputs tested. Notably, even the Cre/VSV-g configuration, which relies on stochastic cargo incorporation in the absence of Gag-mediated packaging, achieved greater reporter activation than Gag-ABE8 VLPs (Fig. 1D and 1G). The marked separation between Cre and ABE8 therefore persisted even when both cargos were compared using the same producer-cell-equivalent framework.

We next asked whether the disparity could be explained by reduced particle production in the ABE8 condition. Gag capsid antigen was detected by ELISA in both Gag-Cre and Gag-ABE8 preparations, with no statistically significant difference in measured Gag concentration between groups; if anything, Gag-ABE8 preparations trended toward higher antigen content (Fig. 1H; Table S1, sheet S1E). Because the absence of a significant difference does not establish particle equivalence, subsequent functional inputs were normalized directly to measured Gag concentration. Reporter cells were treated with VLP preparations normalized to Gag capsid protein concentrations of 3.5, 35, and 350 ng/µL, as determined by ELISA. Cre-VLPs remained markedly more active than ABE8-VLPs at every dose tested (Fig. 1I; Table S1, sheet S1F).

Persistence of the Cre-ABE8 disparity after normalization to structural particle input indicates that differences in gross particle abundance alone cannot explain the functional gap. The remaining candidate steps are cargo incorporation, particle maturation and proteolytic processing, intracellular release, cargo stability, trafficking, nuclear access, and preservation of enzymatic activity, which our data do not distinguish. Increasing particle yield alone was therefore unlikely to be sufficient, and yield and per-particle cargo availability were addressed together in the experiments that follow.

### A defined serum-free collection medium improves functional lentiviral output

Having identified a pronounced difference in functional delivery between Cre- and ABE8-VLPs, we next investigated production-medium optimization as a potential strategy for improving viral particle performance. We developed a serum-free lentiviral collection medium that remained compatible with adherent HEK293T cells, standard tissue-culture plasticware, and routine transient-transfection workflows. Our previously described Lentivirus Collection Medium 2 (LVCTM2) retained 5% HI-FBS in high-glucose DMEM and tested whether metabolic and transcriptional supplementation alone could improve functional output; this serum-containing formulation was used to generate high-titer lentiviral sgRNA libraries for a genome-wide CRISPR/Cas9 knockout screen in mouse HSCs^21^. LVCTM3 eliminated serum, replacing the DMEM base with a 1:1 mixture of DMEM/F12 and RPMI 1640 and reconstituting serum-derived functions from individually sourced defined components (Table S2).

Because LVCTM2 used linear PEI, we first compared it against PEI-MAX. Using the plasmid and PEI-MAX ratios established for library-scale lentiviral production^25^, we tested standard and reduced DNA inputs. In serum-containing medium at standard DNA input, PEI-MAX tended to give higher functional output of mNeonGreen-encoding particles (pJB010) than linear PEI. In LVCTM3, reducing total plasmid input by 66% gave comparable output with either reagent (Fig. S2A). PEI-MAX at the reduced input was used throughout, including for the HI-FBS and LVCTM2 conditions below.

Collecting producer-cell supernatant on two consecutive days and pooling the harvest increased total functional vector recovered per well relative to a single collection, using a second transfer plasmid encoding mammalian codon-optimized tdTomato (pDK007), with each condition applied as an equal fraction of its own harvest (Fig. S2B). Sequential collection was therefore used for all subsequent preparations, including those applied to HSPCs.

Lentiviral particles were produced using pJB010 in HI-FBS-containing medium, LVCTM2, or LVCTM3 at the reduced plasmid input and applied to HEK293T cells at matched volumes. LVCTM3 significantly increased functional transduction activity 3.6-fold above HI-FBS, whereas LVCTM2 produced a smaller, non-significant increase (Figure 2A; Table S3, sheet S3A). Serum-containing medium requires the standard, threefold higher plasmid input to reach its own maximum (Fig. S2A), so LVCTM3 matches the best serum-containing condition using approximately one-third of the plasmid DNA. This advantage was also seen with pDK007, although the packaging and envelope plasmid inputs in this experiment deviated from the standard scheme (see Methods). Particles were produced in LVCTM3 or in HI-FBS-containing medium at a plasmid ratio used routinely in the laboratory, which supplies 1.91-fold more total plasmid DNA and 3.35-fold more PEI-MAX. LVCTM3 gave higher functional output despite the lower total plasmid and transfection reagent input (Fig. S2C).

**Figure 2.**
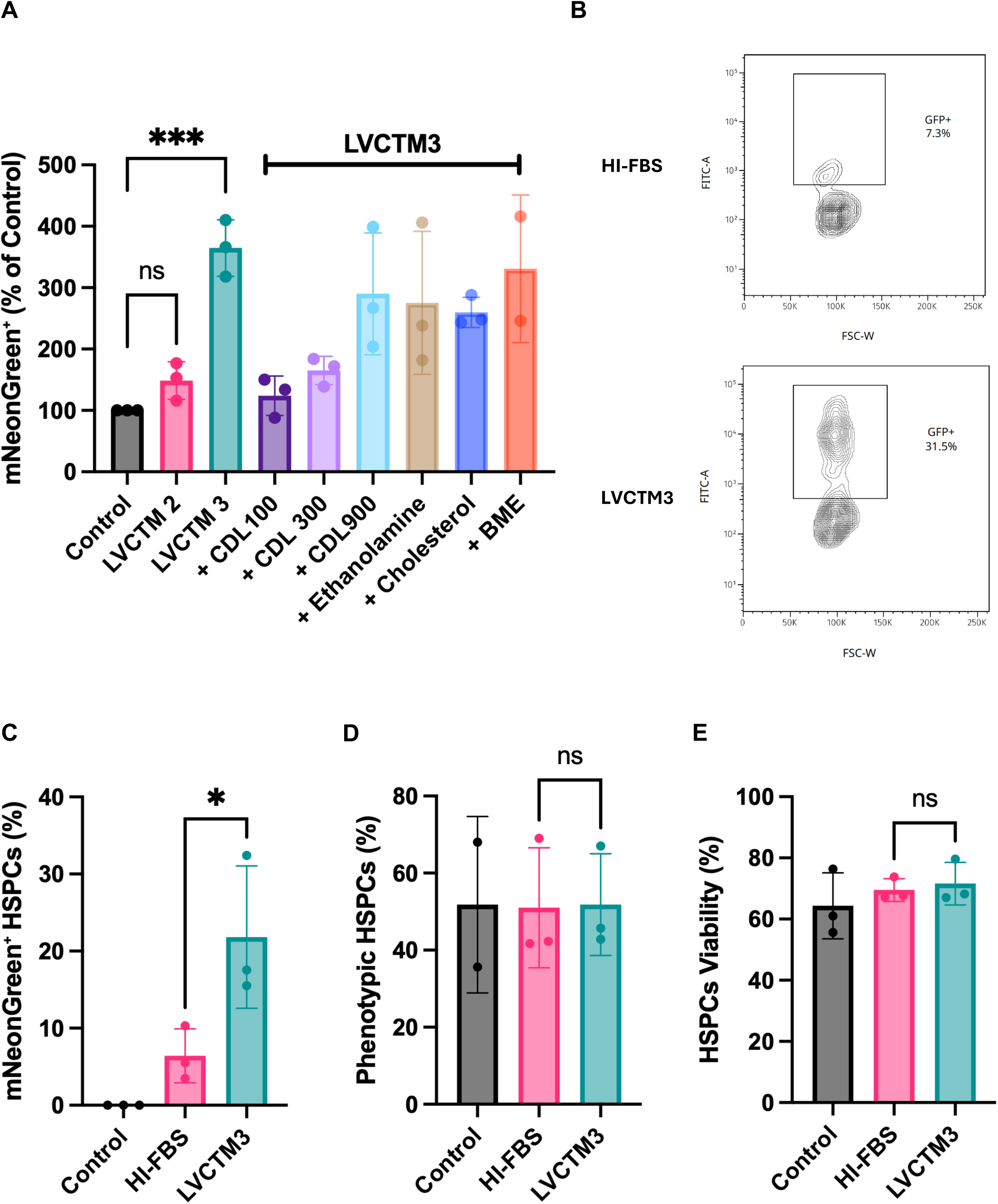
A defined serum-free collection medium improves functional lentiviral output and primary HSPC transduction. **(A)** Functional lentiviral output across production media and supplement conditions. Lentiviral vectors encoding mNeonGreen (pJB010) were produced in heat-inactivated fetal bovine serum-containing medium (HI-FBS; Control), the intermediate LVCTM2 formulation, or the defined serum-free LVCTM3 formulation, all at the reduced plasmid input with PEI-MAX, and LVCTM3 was additionally tested with chemically defined lipid concentrate (CDL) at 1:100, 1:300 or 1:900, cholesterol lipid concentrate at 1×, ethanolamine at 250 µM, or β-mercaptoethanol (BME) at 55 µM. Output was quantified by mNeonGreen reporter transfer and normalized to the corresponding Control within each independent experiment, defined as 100%; consequently, the normalized Control values have zero variance. Statistical significance was assessed by ordinary one-way ANOVA with Šídák’s correction for eight prespecified comparisons: Control versus LVCTM2 (P = 0.9759) and versus LVCTM3 (P = 0.0009), and LVCTM3 versus each supplemented condition (+CDL 1:100, P = 0.0024; +CDL 1:300, P = 0.0124; +CDL 1:900, P = 0.7911; +ethanolamine, P = 0.6093; +cholesterol, P = 0.4134; +BME, P = 0.9990). F(8,17) = 6.222, P = 0.0008. n = 3 per condition except +BME, where n = 2. **(B)** Representative flow cytometry plots of primary mouse HSPCs three days after transduction with lentiviral vectors produced in HI-FBS-containing medium or LVCTM3. mNeonGreen expression indicates lentiviral gene delivery. **(C)** Flow-cytometric quantification of lentiviral reporter delivery into primary mouse HSPCs. Cells were left untransduced or transduced *ex vivo* with concentrated mNeonGreen-expressing lentiviral vectors produced in HI-FBS-containing medium or LVCTM3. Reporter delivery was quantified as the percentage of mNeonGreen-positive cells within viable phenotypic HSPCs, defined as Lin^−^Sca-1⁺c-Kit⁺CD150⁺EPCR⁺. HI-FBS and LVCTM3 were compared using a paired two-tailed t test (t = 4.331, df = 2, three pairs, P = 0.0494). **(D)** Retention of the phenotypically primitive HSPC population following ex vivo lentiviral transduction, quantified as the percentage of viable cells with a Lin⁻Sca-1⁺c-Kit⁺CD150⁺EPCR⁺ phenotype. HI-FBS and LVCTM3 were compared using a two-tailed unpaired Welch’s t test (t = 0.0706, df = 3.895, P = 0.9472). **(E)** Viability of primary mouse HSPCs following lentiviral transduction, compared among untransduced control cells and cells transduced with vectors produced in HI-FBS-containing medium or LVCTM3. HI-FBS and LVCTM3 were compared using a two-tailed unpaired Welch’s t test (t = 0.4609, df = 3.064, P = 0.6756). Data represent mean ± SD from three independent biological replicates (n = 3) unless otherwise indicated. In (D), the untransduced control group comprises two replicates. Individual points denote biological replicates. ns, not significant; *P < 0.05; **P < 0.01; ***P < 0.001. See also Figure S2, S3 and Table S3.

Because the defined formulation already matched or exceeded serum-containing medium, we tested whether functional output could be increased further using lipid supplements commonly associated with lentiviral production. Lipid and cholesterol supplementation has been reported to increase the infectivity of VSV-G-pseudotyped particles, although the reported benefit is not consistent across studies^26–28^. LVCTM3 was tested alone or supplemented with chemically defined lipid concentrate at 1:100, 1:300, or 1:900; cholesterol lipid concentrate at 1×; ethanolamine at 250 µM; or β-mercaptoethanol (BME) at 55 µM. None of these additions increased functional output above that of the base formulation, and chemically defined lipid concentrate at 1:100 and 1:300 significantly reduced it (Figure 2A; Table S3, sheet S3A). Notably, ITS-X already supplies ethanolamine at approximately 30 µM, and an eightfold increase conferred no additional benefit. LVCTM3 therefore behaves as a minimal defined medium in which further supplementation is either neutral or counterproductive.

To determine whether the improvement extended beyond permissive reporter cell lines, we evaluated primary mouse HSPCs, a preclinical gene therapy model that is difficult to transduce efficiently without compromising stem-cell properties. HSPCs were transduced *ex vivo* with concentrated mNeonGreen-expressing vectors produced in either HI-FBS-containing medium or LVCTM3. Representative flow cytometry plots showed a clear increase in the mNeonGreen-positive population following treatment with LVCTM3-produced vector (Fig. 2B), and quantification across replicates gave reporter delivery in 21.8% of viable phenotypic HSPCs compared with 6.4% for HI-FBS-produced vector (Fig. 2C; Table S3, sheet S3B). No significant difference in retention of the Lin^−^Sca-1⁺c-Kit⁺CD150⁺EPCR⁺ phenotype (Fig. 2D; Table S3, sheet S3C) or viability (Fig. 2E; Table S3, sheet S3D) was observed. Additional validation was performed independently in two laboratories using their own vector preparations. The first laboratory confirmed dose-dependent transduction using Thy1.1 as a reporter without compromising retention of the phenotypically primitive population (Fig. S2D and S2E). The second laboratory compared vectors produced in LVCTM3 with those produced in mouse HSPC culture medium using an mCherry reporter (Fig. S2F). LVCTM3 therefore improved functional lentiviral delivery into mouse HSPCs.

### LVCTM3-based production and cargo engineering improve functional ABE8-eVLP delivery

Having established that LVCTM3 improved lentiviral transduction activity, we returned to the limited ABE8-VLP performance identified in Figure 1 to investigate strategies for improving functional editing. Throughout this study, Cre activity was measured in LoxP-tdTomato (Ai14)^23^ reporter fibroblasts and ABE8 activity in TREE reporter^24^ HEK293T cells, so comparisons between the two cargos are made across distinct reporter cell types. To distinguish reduced intrinsic editor activity from limitations associated with particle-mediated delivery, wild-type HEK293T cells were co-transfected with the Ai9 LoxP reporter plasmid^23^ and Gag-Cre expression plasmid^5^ or with the TREE reporter plasmid and Gag-ABE8 and sgRNA expression plasmids^24^. Direct plasmid transfection produced robust ABE8-mediated editing that exceeded Cre-mediated reporter activation (Fig. 3A; Table S4, sheet S4A), confirming that the Gag-ABE8 fusion is catalytically competent when expressed directly in target cells. In contrast, delivery of the same editor through baseline VLPs produced approximately 300-fold lower editing (Fig. 3B; Table S4, sheet S4B). When expressed as the ratio of Cre to ABE8 activity within each delivery route, the disparity increased approximately 3,200-fold upon transition from plasmid expression to particle-mediated delivery (Fig. 3C; Table S4, sheet S4C). Together, these results indicate that the pronounced loss of ABE8 activity is associated with particle-mediated delivery rather than intrinsically poor catalytic activity of the Gag-ABE8 fusion.

**Figure 3.**
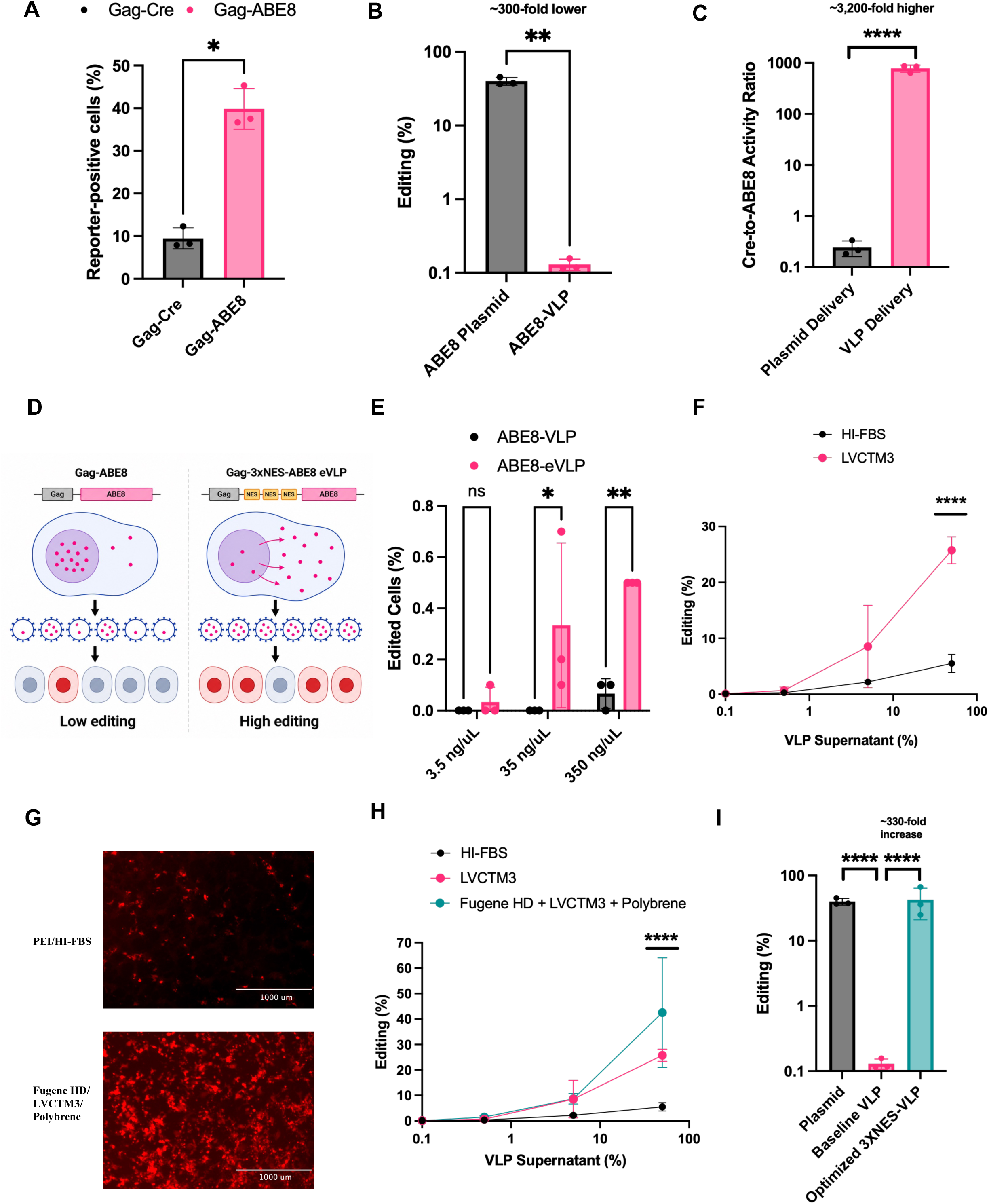
Optimization of ABE8-VLP production identifies LVCTM3-based conditions that enhance base editor delivery. **(A)** Comparison of Cre- and ABE8-mediated reporter activation following transient plasmid cotransfection in wild-type HEK293T cells. Cells were cotransfected with Gag-Cre and the Ai9 reporter plasmid or with Gag-ABE8, the corresponding sgRNA, and the TREE reporter plasmid. Cre-mediated recombination and ABE8-mediated base editing were quantified by flow cytometry as the percentage of tdTomato-positive cells. Statistical significance was assessed using a paired two-tailed t test (t = 8.244, df = 2, three pairs, P = 0.0144). **(B)** Comparison of ABE8 activity following direct plasmid transfection or VLP-mediated delivery. Editing was quantified as the percentage of tdTomato-positive TREE reporter cells. The fold difference was calculated by dividing the mean editing efficiency following plasmid transfection (39.83%) by that following VLP-mediated delivery, using the latter (0.13%) as the reference value. Statistical significance was assessed using a paired two-tailed t test (t = 14.44, df = 2, three pairs, P = 0.0048). **(C)** Ratio of Cre to ABE8 functional activity following plasmid transfection or VLP-mediated delivery, displayed on a logarithmic scale. Cre activity was quantified in LoxP-tdTomato (Ai14) reporter cells and ABE8 activity in TREE reporter cells, using tdTomato expression. Ratios were calculated per replicate as the percentage of Cre reporter-positive cells divided by the percentage of ABE8 reporter-positive cells within each delivery route. The fold difference was calculated by dividing the arithmetic mean of the Cre-to-ABE8 activity ratios for VLP-mediated delivery (783.80) by that for plasmid transfection (0.2424), yielding an approximately 3,200-fold difference. Individual ratios were log₁₀-transformed before statistical analysis, and conditions were compared using a two-tailed unpaired Welch’s t test (t = 38.61, df = 3.064, P < 0.0001). **(D)** Schematic of the eVLP architecture. Addition of three nuclear export signals (3xNES) was designed to increase cytoplasmic localization of GAG-ABE8 fusion in producer cells and thereby enhance incorporation into VLPs and functional delivery to recipient cells. **(E)** Functional comparison of baseline ABE8-VLP and ABE8 eVLP across Gag-normalized VLP inputs of 3.5, 35 and 350 ng/µL. Editing was quantified as the percentage of tdTomato-positive TREE reporter cells. Statistical significance was assessed by ordinary two-way ANOVA (n = 3 per condition, 18 observations), followed by Šídák’s multiple-comparisons test comparing VLP configurations within each input. Two-way ANOVA revealed significant main effects of VLP configuration (F(1,12) = 17.45, P = 0.0013) and VLP input (F(2,12) = 5.848, P = 0.0169), with no significant configuration × input interaction (F(2,12) = 3.545, P = 0.0617). Šídák-adjusted P values were 0.9875, 0.0319 and 0.0061 at 3.5, 35 and 350 ng/µL, respectively. **(F)** Effect of producer-cell culture medium on ABE8 eVLP activity. Particles were produced in HI-FBS-containing medium or LVCTM3 and applied to recipient reporter cells across increasing supernatant doses. Editing was quantified as the percentage of tdTomato-positive TREE reporter cells. Statistical significance was assessed by ordinary two-way ANOVA followed by Šídák’s multiple-comparisons test comparing HI-FBS and LVCTM3 within each dose (adjusted P = 0.0548 at 5% and P < 0.0001 at 50%; ns at 0.1% and 0.5%). **(G)** Representative fluorescence microscopy images of TREE reporter cells treated with ABE8-eVLPs produced under baseline PEI/HI-FBS conditions or optimized FuGENE HD/LVCTM3/Polybrene conditions. tdTomato-positive cells indicate functional ABE8-mediated editing. Scale bars, 1000 µm. **(H)** Quantification of ABE8-mediated editing following progressive optimization of production conditions. Particles produced under HI-FBS, LVCTM3, or optimized FuGENE HD/LVCTM3/Polybrene conditions were applied to TREE reporter cells across increasing supernatant doses. Editing was quantified as the percentage of tdTomato-positive cells. The data for the HI-FBS and LVCTM3 conditions are the same measurements presented in (F), replotted alongside the optimized condition. Statistical significance was assessed by ordinary two-way ANOVA followed by Dunnett’s multiple-comparisons test (four families, two comparisons per family) using the optimized condition as the reference within each dose (at 50%: adjusted P < 0.0001 versus HI-FBS and P = 0.0094 versus LVCTM3; ns at all lower doses). **(I)** Comparison of ABE8 activity following direct plasmid transfection, baseline VLP delivery, and optimized eVLP delivery, displayed on a logarithmic scale. Individual values were log₁₀-transformed before analysis. Editing was quantified as the percentage of tdTomato-positive TREE reporter HEK293T cells. Statistical significance was assessed by ordinary one-way ANOVA followed by Šídák’s multiple-comparisons test for three prespecified comparisons (plasmid versus baseline VLP, adjusted P < 0.0001; baseline VLP versus optimized eVLP, P < 0.0001; plasmid versus optimized eVLP, P > 0.9999). The approximately 330-fold improvement was calculated as the ratio of arithmetic mean editing efficiencies of optimized eVLP and baseline VLP using untransformed data. Data represent mean ± SEM from three independent biological replicates (n = 3). Individual points denote biological replicates. ns, not significant; *P < 0.05; **P < 0.01; ****P < 0.0001. See also Figure S1, S3 and Table S4.

We next tested whether guide RNA availability contributed substantially to the low activity of baseline ABE8 VLPs. Cre plasmid titration with a cotransfected Ai9 reporter plasmid in wild-type HEK293T cells, and ABE8 and sgRNA plasmid titrations with a cotransfected TREE reporter plasmid, each showed saturating dose-response behavior following direct transfection (Fig. S1A-S1C). A two-dimensional titration of ABE8 and sgRNA plasmids (1-100 fmol each) showed that editing reached 30.2% at 50 fmol of ABE8 and 100 fmol of sgRNA. At a fixed ABE8 input of 50 fmol, reducing sgRNA input from 100 to 1 fmol decreased editing to 20.7%. In contrast, reducing ABE8 input from 50 to 1 fmol decreased editing to 6.6% despite maintaining sgRNA input at 100 fmol, suggesting that editing was more sensitive to ABE8 plasmid input than to sgRNA plasmid input under the conditions tested (Fig. S1D). During VLP production, varying the ABE8:sgRNA plasmid ratio from 1:1 to 1:20 did not improve editing (Fig. S1E), alternative sgRNA expression and processing strategies based on Csy4, ribozymes, or tRNA did not outperform the standard U6 configuration (Fig. S1F). Within the conditions tested, guide RNA abundance or processing therefore did not appear to account for the major functional deficit.

We then evaluated two complementary strategies to improve ABE8 VLP activity. First, we tested a previously described engineered VLP (eVLP) architecture that incorporates three nuclear export signals (3xNES)^4^. This architecture was designed to promote cytoplasmic localization of the Gag-editor fusion in producer cells while allowing proteolytic release of the editor during particle maturation (Fig. 3D). At matched Gag-normalized inputs, eVLP consistently outperformed the baseline configuration, with significant increases at 35 ng/µL and 350 ng/µL but not at 3.5 ng/µL (Fig. 3E; Table S4, sheet S4D). This is consistent with increased cytoplasmic availability of Gag-ABE8 expanding the pool of editor available for incorporation into budding VLPs. However, although eVLP improved editing, it only modestly reduced the functional disparity between Cre and ABE8 and therefore did not resolve the broader cargo-dependent limitation in VLP delivery.

Second, we asked whether the production environment could further improve the eVLP system. VLPs produced in LVCTM3 showed substantially greater functional editing than particles produced in HI-FBS-containing medium across the supernatant dose range, reaching approximately 26% compared with 5% at the highest dose (Fig. 3F; Table S4, sheet S4E). This extends the benefit of LVCTM3 beyond conventional lentiviral vectors to genome-editing VLPs, establishing production-medium optimization as a shared strategy across distinct cargo-delivery systems.

We next evaluated additional production and delivery conditions using eVLPs. Among the transfection reagents tested (PEI-MAX, jetPRIME, and FuGENE HD), FuGENE HD yielded the highest editing activity at the upper VLP inputs (Fig. S1G). Sequential harvest on consecutive days also yielded greater activity than either single-day collection (Fig. S1H). Based on these findings, we evaluated a combined workflow incorporating FuGENE HD transfection, LVCTM3 production, and Polybrene during target-cell delivery. Fluorescence microscopy showed a marked increase in eVLP-mediated reporter activation relative to baseline conditions (Fig. 3G), and quantitative analysis confirmed editing above 40% at the highest VLP input (Fig. 3H; Table S4, sheet S4F). At this dose, the optimized condition significantly exceeded both HI-FBS production and LVCTM3 alone (Fig. 3H; Table S4, sheet S4F).

Finally, we compared the original Gag-ABE8 VLP configuration with the optimized eVLP workflow, using direct transfection of Gag-ABE8 plasmid as a reference for editing activity. The optimized workflow increased editing approximately 330-fold relative to the original VLP configuration, reaching editing levels comparable in magnitude to those obtained by plasmid transfection (Fig. 3I; Table S4, sheet S4G). Editing with the original VLP configuration was significantly lower than with either the optimized eVLP workflow or direct plasmid transfection. These results demonstrate the substantial improvement in ABE8-mediated editing achieved through the combined optimization strategy.

## DISCUSSION

Our findings establish production-medium composition as a shared determinant of functional lentiviral vector and VLP performance. LVCTM3 increased lentiviral transduction activity by 3.6-fold (Fig. 2A) and eVLP-mediated editing by approximately 5-fold (Fig. 3F), demonstrating that optimizing the production environment can benefit distinct retroviral delivery platforms. Although the contributions of individual medium components remain unresolved, the lack of additional benefit from further supplementation suggests that the complete LVCTM3 formulation is sufficient to support improved functional transduction activity at the reduced plasmid input tested.

Although the improved functional performance cannot be attributed specifically to serum removal, the defined, serum-free composition of LVCTM3 may independently benefit downstream purification and product characterization by reducing the introduction of serum-derived impurities^14–16^. Such considerations are particularly relevant when vectors are applied to sensitive primary cells, including HSPCs, where efficient gene transfer must be balanced against preservation of cellular function. Beyond its potential purification advantages, LVCTM3-produced vectors improved transduction of primary mouse HSPCs without detectable changes in short-term viability or primitive immunophenotype. Whether these findings extend to long-term stem cell function remains to be established.

The pronounced difference between Cre- and ABE8-VLP activity raises important questions about how functional particle delivery should be evaluated. The persistence of the Cre-ABE8 disparity after normalization to Gag content indicates that differences in structural protein abundance alone are insufficient to explain the functional gap, suggesting that cargo-specific limitations arise at other stages of particle production or delivery. Effective VLP development may therefore require coordinated optimization of cargo architecture, producer-cell conditions, and recipient-cell delivery. This approach could complement recent producer-cell engineering strategies, including MAF1 disruption, which has been shown to improve base-editor eVLP potency through increased guide RNA packaging^19^.

Beyond research-scale applications, improving functional retroviral particle performance may have important implications for therapeutic manufacturing. Clinical gene therapies require substantial quantities of functional lentiviral vectors, making production efficiency an essential criterion for manufacturing capacity^29–31^. By increasing the transduction activity of collected lentiviral preparations within conventional adherent HEK293T workflows, LVCTM3 could potentially reduce the production input required to achieve a given functional outcome. Similar considerations apply to genome-editing VLPs, whose potential for in vivo therapeutic delivery has been demonstrated in recent studies^4,6,32^. Systemic delivery introduces additional challenges in tissue targeting and functional cargo delivery, potentially increasing production demands. In our initial experiments, ABE8-VLPs achieved only 0.13% editing at 150 producer-cell equivalents per recipient cell, whereas Cre-VLPs achieved approximately 99% reporter activation at one-tenth of that input. Although these reporters differ in cell type as well as in readout, the disparity highlights the importance of evaluating functional performance relative to producer-cell input. Combining LVCTM3 with cargo and workflow optimization increased ABE8-VLP editing approximately 330-fold, exceeding 40% at the highest input and highlighting its potential for therapeutic VLP production, although manufacturing efficiency and scalability remain to be evaluated.

How production-medium optimization integrates with emerging VLP engineering and manufacturing strategies remains to be determined. Establishing standardized measures of functional activity, particle composition, and cargo delivery will be essential for assessing scalability and therapeutic applicability. Together, our findings provide a foundation for further optimization of defined collection media for lentiviral vectors and genome-editing VLPs.

## LIMITATIONS OF THE STUDY

Several limitations bound these conclusions. LVCTM3 was benchmarked against serum-containing medium, the condition it is intended to replace, but not against a commercial chemically defined serum-free medium. The editing efficiencies reported here were obtained with different reporters, target loci, and producer cells from those used in published eVLP studies and are not directly comparable to them. Functional output was quantified by reporter transfer and by allele-level quantification at an integrated reporter locus rather than at an endogenous target. Physical particle content was determined for VLPs by Gag antigen ELISA but not for lentiviral vectors, and no lentiviral physical or infectious titer is reported. The ratio of Gag-cargo to Gag-Pol plasmid, which influences particle assembly, was not systematically varied, so the absolute magnitude of the baseline ABE8 deficit may depend on this parameter. Cre and ABE8 activities were also measured in different reporter lines, fibroblasts and HEK293T cells respectively, so the magnitude of the Cre-ABE8 disparity may partly reflect differences in the transducibility of these lines rather than cargo alone. The optimized workflow combined FuGENE HD transfection, LVCTM3 production, and Polybrene during delivery, and the individual contribution of each component was not determined. Assessment of HSPCs was restricted to short-term viability and immunophenotype; colony-forming, multilineage differentiation, and transplantation assays are required to establish preservation of stem cell function. Primary-cell validation was limited to mouse HSPCs, and extension to human HSPCs or other primary cells remains to be established. Production was performed with transiently transfected adherent cells at plate scale, so the workflow is accessible and reproducible rather than demonstrated to be scalable.

## RESOURCE AVAILABILITY

### Lead contact

Further information and requests for resources and reagents should be directed to and will be fulfilled by the Lead Contact, Joydeep Bhadury.

### Materials availability

Plasmids generated in this study will be deposited with Addgene or available from the corresponding authors.

### Data and code availability

All quantitative flow cytometry data and ddPCR results supporting the findings of this study are reported within the manuscript and supplemental items. This paper does not report original code. Additional metadata required to reanalyze the optimization experiments reported here are available from the Lead Contact upon reasonable request.

## ACKNOWLEDGMENTS

We thank the Stanford Stem Cell Institute FACS Core for access to flow cytometers, and all members of our laboratory for insightful discussions. C.T.C. and H.N. acknowledge support from the Bachrach Family Foundation. F.P.S. was supported in part by a National Science Foundation Graduate Research Fellowship and a Pat Tillman Foundation Scholarship. T.K.T. acknowledges support from an A*STAR National Science Scholarship and a Stanford University School of Medicine Dean’s Postdoctoral Fellowship (2026/2027). D.W. acknowledges support from Clinician Scientist Development Award FAN-2207-39823 from the National Multiple Sclerosis Society and the American Brain Foundation. J.B. was supported in part by an International Postdoc grant (2017-0034) from the Swedish Research Council and by the Assar Gabrielsson Foundation, Sweden. J.B. and H.N. acknowledge support from the Robert J. Kleberg, Jr. and Helen C. Kleberg Foundation (2020 Fall Medical Research Study Application) for parts of this project. H.N. also acknowledges support from anonymous donors. Figures were created in part using BioRender.

## AUTHOR CONTRIBUTIONS

S.H. and C.T.C. designed the study, performed the virus-like particle and primary HSPC experiments, analyzed data, and wrote and revised the manuscript. R.E. and Y.O. contributed to the virus-like particle experiments. A.D. and J.Z. contributed to the LVCTM3 experiments. F.P.S. developed the ddPCR assays. D.K. performed the lentiviral harvest and transfer plasmid comparison experiments. T.K.T. and K.L. performed independent HSPC transduction and phenotypic analysis. D.W. performed independent HSPC transduction. J.B. developed LVCTM3, performed experiments, analyzed data, supervised the research, and wrote and revised the manuscript. H.N. supervised the research and acquired funding. All authors read and approved the manuscript.

## DECLARATION OF GENERATIVE AI AND AI-ASSISTED TECHNOLOGIES IN THE WRITING PROCESS

During the preparation of this work the authors used ChatGPT, Google Gemini and Anthropic Claude for editing of the manuscript and for literature retrieval. After using these tools/services, the authors reviewed and edited the content as needed and take full responsibility for the content of the publication.

## STAR★Methods

### KEY RESOURCES TABLE

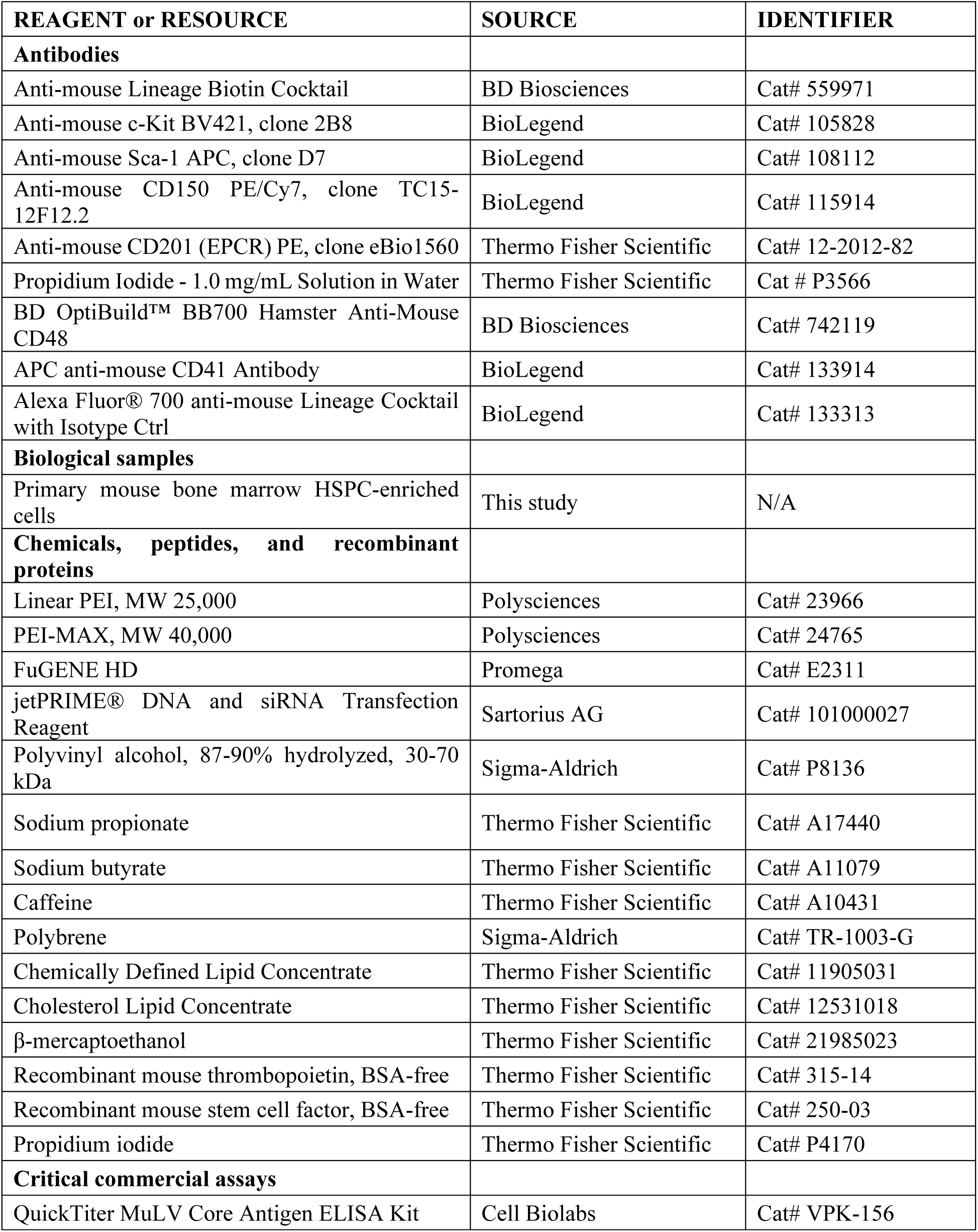
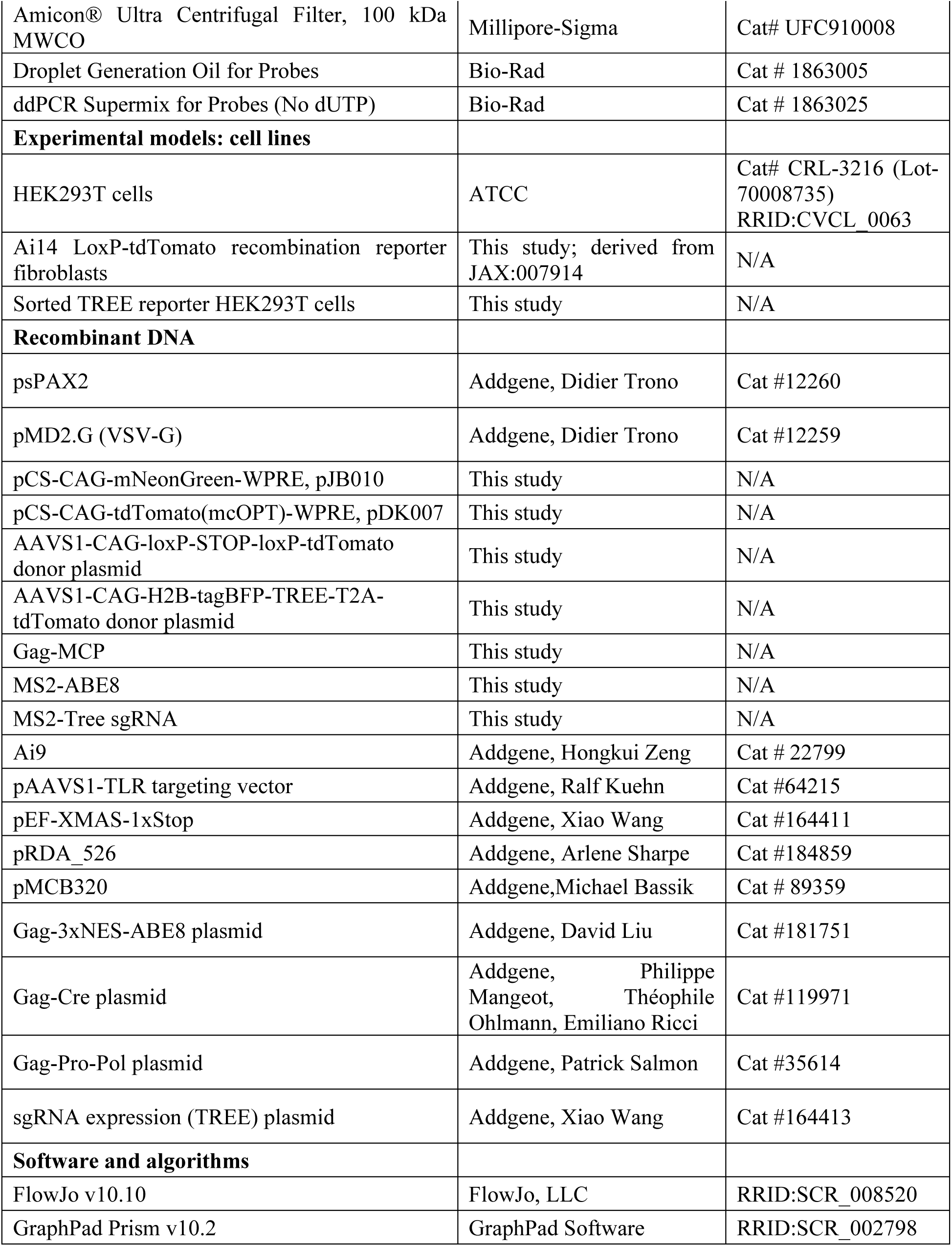

### EXPERIMENTAL MODEL AND STUDY PARTICIPANT DETAILS

#### Cell lines

Wild-type HEK293T cells were used as producer cells for lentiviral vector and virus-like particle production. HEK293T cells were maintained in high-glucose DMEM containing stable L-glutamine, sodium pyruvate, and 10% heat-inactivated fetal bovine serum at 37°C in a humidified incubator with 5% CO₂. HEK293T cells used for lentiviral vector production were between passages 15 and 18 where indicated. For 12-well lentiviral vector production experiments, HEK293T cells were seeded at 9.5 × 10⁴ cells per well one day before transfection. For 10 cm VLP production experiments, 7 × 10⁶ HEK293T cells were seeded one day before transfection. For 15 cm lentiviral vector or eVLP production experiments, 1.5 × 10⁷ HEK293T cells were seeded one day before transfection to achieve approximately 70-80% confluency at the time of transfection.

TREE reporter HEK293T cells were used to evaluate ABE8-VLP-mediated base editing. TREE reporter HEK293T cells contained a CAG-driven BFP cassette followed by a tdTomato reporter disrupted by a premature stop codon. ABE8-mediated A-to-G editing restores tdTomato expression, allowing base-editing activity to be quantified by flow cytometry. TREE reporter HEK293T cells were maintained at 37°C in a humidified incubator with 5% CO₂.

Fibroblasts carrying an integrated LoxP-tdTomato recombination reporter were used to assess Cre-VLP activity. These cells were derived from Ai14 mice (JAX:007914), which carry Rosa26-CAG-loxP-STOP-loxP-tdTomato-WPRE, in which functional Cre delivery excises the STOP cassette and activates tdTomato expression. For transient reporter assays in wild-type HEK293T cells, the corresponding Ai9 targeting vector was cotransfected as an episomal reporter plasmid. Ai9 and Ai14 differ only in an att site-flanked PGK-Neo selection cassette retained in Ai9 and removed in Ai14, and give equivalent tdTomato fluorescence^23^, so recombination frequencies measured in the two formats are directly comparable. Reporter fibroblast cultures were maintained at 37°C in a humidified incubator with 5% CO₂.

#### Primary mouse HSPC-enriched cells

Primary mouse hematopoietic stem cell-enriched populations were isolated from mouse bone marrow and used for *ex vivo* lentiviral transduction assays as described previously^33^. Briefly, HSPC-enriched cells were cultured in serum-free HSC culture medium consisting of Ham’s F-12 medium supplemented with 0.1% polyvinyl alcohol, 1% HEPES, 1% penicillin-streptomycin-glutamine, 1% ITS-X, 100 ng/mL recombinant mouse thrombopoietin, and 10 ng/mL recombinant mouse stem cell factor. HSPC-enriched populations were transduced under hypoxic conditions at 37°C, 5% CO₂, and 5% O₂.

#### Generation of Cre and ABE8 reporter HEK293T cell lines

Both reporter donors were constructed in the pAAVS1-TLR targeting vector^34^, retaining its AAVS1 homology arms and puromycin-resistance cassette. For the Cre reporter, the loxP-STOP-loxP-tdTomato cassette from Ai9 (Addgene #22799) was cloned downstream of the CAG promoter. For the ABE8 reporter, a cassette based on the TREE reporter pEF-XMAS-1xStop^24^ was cloned into the same backbone under the CAG promoter. The modified cassette encoded H2B–TagBFP upstream of the T2A sequence and editable stop codon, with tdTomato downstream. Wild-type HEK293T cells were transfected with 1 µg of Cre reporter donor DNA and 6 µg of polyethylenimine (PEI), or with 300 ng of ABE8 reporter donor DNA and 3 µg of PEI per well of a 24-well plate. Following donor transfection, cells were electroporated in Opti-MEM using a Lonza 4D-Nucleofector (program CM-130) with a ribonucleoprotein complex containing 6 µg of HiFi Cas9 (IDT) and 3.2 µg of AAVS1-targeting synthetic sgRNA (Synthego) per 20 μl reaction (spacer, 5′-GTCACCAATCCTGTCCCTAG-3′). For the Cre reporter line, electroporation was performed the day after transfection, and cells were subsequently selected with 2 µg/mL puromycin.

### METHOD DETAILS

#### LVCTM2 and LVCTM3 formulation

Lentivirus Collection Medium 2 (LVCTM2) is a serum-supplemented viral harvest medium prepared as described^21^. Lentivirus Collection Medium 3 (LVCTM3) is a serum-free collection medium prepared from a 1:1 mixture of DMEM/F12 and RPMI 1640. Complete compositions of both media, including stock concentrations, per-batch volumes and final concentrations for a 50 mL batch, are given in Table S2. Neither medium contains β-mercaptoethanol. Because both basal media in LVCTM3 contain glutamine (DMEM/F12 as L-alanyl-L-glutamine and RPMI 1640 as L-glutamine), together contributing approximately 2 mM at the volumes used, supplemental GlutaMAX was added at 0.5 mM rather than the 2 mM used in LVCTM2, giving a comparable total glutamine concentration. When glutamine-free basal media are substituted, the supplement is returned to 2 mM.

#### Lentiviral vector production

Culture vessels were pre-coated with 0.002% poly-L-lysine in dPBS for at least 10 min at room temperature, aspirated, and seeded without rinsing. HEK293T cells were seeded at 20,000 cells/cm² three days before transfection, or 40,000 cells/cm² two days before, to reach 80-90% confluency at the time of transfection. Vessel catalogue numbers and growth areas are given in Table S5.

Lentiviral vectors were produced by transient co-transfection with psPAX2, pMD2.G and the mNeonGreen-expressing transfer plasmid pJB010. Plasmid inputs were derived from the mass amounts specified for library-scale lentiviral production^25^, converted to a molar basis and normalized to culture surface area, at 0.0043 pmol/cm² psPAX2, 0.0040 pmol/cm² pMD2.G and 0.0090 pmol/cm² pJB010. For comparison, the high-DNA condition used 0.104 µg/cm² psPAX2, 0.068 µg/cm² pMD2.G and 0.137 µg/cm² pJB010 (0.309 µg/cm² total), corresponding to 18.17 µg and 6.21 µg total plasmid DNA per 10 cm dish under high- and low-DNA conditions respectively, a reduction of approximately 66%. Plasmid masses, PEI-MAX volumes and complex volumes for any transfer plasmid size and culture format can be calculated using the accompanying spreadsheet (Table S5).

Transfection complexes were prepared in transfection medium (1:1 DMEM/F12 and RPMI 1640 with 7.5 mM HEPES) in polypropylene tubes. PEI-MAX was added at 3 µg per µg plasmid DNA^25^, from a 1 mg/mL stock, adjusted to pH 7.0-7.1. The complex volume was 10% of the culture medium volume, divided equally between a PEI-MAX tube and a plasmid tube. The PEI-MAX tube was added to the plasmid tube, mixed immediately, incubated for 15 min at room temperature, and added dropwise to the cells. Any transfection complex prepared in media besides transfection medium is noted in the respective experiments.

At 14-20 h after transfection the transfection medium was replaced with LVCTM3, standard HEK293T medium, or LVCTM2 as indicated. For media-comparison experiments the supplement conditions listed in Table S2 were additionally tested, comprising LVCTM3 with chemically defined lipid concentrate at 1:100, 1:300 or 1:900, ethanolamine (2-aminoethanol) at 250 µM, cholesterol lipid concentrate at 1×, or β-mercaptoethanol at 55 µM.

Supernatant was collected approximately 24 h after the medium change. For sequential-harvest conditions the vessel was replenished with fresh medium and collected again approximately 24 h later; the first collection was held on wet ice at 4°C and pooled with the second before processing. Pooled or single collections were centrifuged at 500 × g for 5 min at 4 °C to remove cellular debris and filtered through a 0.45 µm low-protein-binding PES filter before concentration or functional transduction assay.

For concentrated preparations used in primary cell transduction, HEK293T producer cells between passages 15 and 18 were seeded in 15 cm plates at 1.5 × 10⁷ cells per plate to reach 70-80% confluency at transfection, and parallel productions were performed in heat-inactivated FBS-containing medium or LVCTM3. Clarified supernatants were concentrated using 100 kDa molecular-weight-cutoff centrifugal filter (Amicon) units to a retentate volume of approximately 200 µL, brought to 1 mL with sterile PBS, and stored at -80 °C until use.

For the harvest comparison (Fig. S2B), lentiviral particles encoding mammalian codon-optimized (mcOPT) -tdTomato (pDK007, 11.1 kb) from the same backbone used for pJB010 were produced in 12-well plates at 0.064 µg psPAX2, 0.116 µg pMD2.G and 0.28 µg transfer plasmid (0.46 µg total), applied identically in both arms; plasmids and PEI-MAX (1.04 µg) were each diluted in 12.4 µL Opti-MEM, combined, incubated for 15 min at room temperature, and added dropwise. For sequential collection, supernatant was collected 48 h after transfection, held at 4 °C and replaced with fresh medium; a second collection was taken at 72 h and pooled with the first. Single-collection samples were harvested at 72 h only. Each sample was applied to recipient cells as 10% of its own harvest, corresponding to 100 µL of a 1 mL single collection or 200 µL of a 2 mL sequential collection.

For Fig. S2C, pDK007 particles were produced in 6-well plates at the same per-area inputs, corresponding to 0.16 µg psPAX2, 0.29 µg pMD2.G and 0.65 µg transfer plasmid (1.10 µg total), or 0.0024 pmol/cm² psPAX2, 0.0079 pmol/cm² pMD2.G and 0.0090 pmol/cm² transfer plasmid. Plasmids and PEI-MAX (2.6 µg) were each diluted in 31 µL Opti-MEM, combined, incubated for 15 min at room temperature, and added dropwise. In HI-FBS-containing medium, the serum-based input used routinely in the laboratory was applied, comprising 1.40 µg psPAX2, 0.35 µg pMD2.G and 0.35 µg transfer plasmid (2.10 µg total) in 87 µL Opti-MEM, to which PEI-MAX (8.7 µg) was added directly before a 15-min incubation. Supernatant was collected on two consecutive days and pooled, and each condition was applied to recipient cells as an equal fraction of its own harvest. Production and transduction used a separate 293T stock (ATCC) maintained in the laboratory; lot information was not recorded. Complexes for both experiments (Fig. S2B and S2C) were prepared in Opti-MEM at the volumes stated, rather than in transfection medium at 10% of the culture volume.

For Fig. S2F, lentiviral particles were produced in 10 cm dishes (53 cm²) at the low DNA molar input described above, using pMCB320^35^ as transfer plasmid. Vector was produced in either mouse HSC culture medium^33^ or LVCTM3, and applied to HSPCs. Production and transduction were performed in a separate laboratory using its own 293T stock, independently prepared vector, and a different analysis protocol.

#### Lentiviral transduction assays

To quantify functional lentiviral output, target cells were transduced with equal volumes of unconcentrated vector-containing supernatant generated under each production condition. Transduction efficiency was measured as the percentage of mNeonGreen-positive cells by flow cytometry, with fluorescence-intensity distributions shown where representative histograms are presented. Raw mNeonGreen-positive percentages were normalized to the standard HEK293T medium control, defined as 100%, and compared across production media and LVCTM3-based supplementation conditions.

For *ex vivo* transduction of primary cells, 1.0 × 10⁵ mouse HSPCs were incubated with 100 µL of concentrated lentiviral vector produced in heat-inactivated FBS-containing medium or LVCTM3. Transductions were performed in 1.5 mL microcentrifuge tubes under hypoxic conditions for 6 h. Cells were then washed twice with PBS containing 0.1% polyvinyl alcohol, plated into CellBIND 24-well plates in mouse HSC culture medium, and cultured for 3 days before flow cytometric analysis.

#### HSPC flow cytometry

Three days after transduction, cells were analyzed by flow cytometry to quantify mNeonGreen expression, viability, and HSPC surface phenotype. For staining, cells were resuspended in 100 µL PBS containing 0.1% polyvinyl alcohol and incubated with 0.25 µL biotin-conjugated lineage antibody cocktail for 30 min at 4°C. Cells were then washed and resuspended in antibody staining cocktail^36^ containing 2 µL c-Kit-BV421, 1 µL Sca-1-APC, 1 µL APC/Cy7-streptavidin, 1 µL CD150-PE/Cy7, and 2 µL EPCR-PE in PBS containing 0.1% polyvinyl alcohol. Cells were incubated for 30 min at 4°C, washed with 1 mL PBS containing 0.1% polyvinyl alcohol, centrifuged at 440 × g for 5 min, and resuspended in 100 µL PBS containing 0.1% polyvinyl alcohol. Propidium iodide was added at a 1:1000 dilution immediately before acquisition for dead-cell exclusion. Viable HSPC-enriched populations were defined as Lin⁻Sca-1⁺c-Kit⁺CD150⁺EPCR⁺.

This procedure applies to the experiments in Figure 2; analysis protocols related to Figures S2E and S2F used by the independent laboratories are described separately.

#### Independent validation of HSPC transduction

Independent validation of LVCTM3-mediated HSPC transduction (Figure S2D and S2E) was performed in a separate laboratory using an independently produced vector and a different analysis protocol. Vector was produced in LVCTM3 as described above using the transfer plasmid pRDA_526^37^, a lentiviral vector encoding a constitutive sgRNA cassette and a Thy1.1 transduction marker, and concentrated 50-fold. Transduction was therefore quantified by THY1.1/CD90.1 surface staining rather than by fluorescent reporter expression.

Cells were blocked with Mouse FcX (anti-CD16/CD32, clone 93; 1:200) for 10 min at room temperature, then stained with anti-THY1.1/CD90.1-FITC (clone S20007C; 1:250), anti-Lineage-AF700 cocktail (Gr-1, Ter119, CD4, CD8, B220, CD127; 1:500), anti-cKIT-BV421 (Pacific Blue) (clone: 2B8, 1:100), anti-CD201-PE (clone eBio1560; 1:50), anti-CD48-PE/Cy5 (clone HM48-1; 1:200), anti-Sca-1-PE/Cy7 (clone D7; 1:100), anti-CD150-APC (clone TC15-12F12.2; 1:25) and anti-CD41-APC/Cy7 (clone eBioMWReg30; 1:200). Cells were incubated for 30 min at 4 °C, washed with 1 mL PBS containing 0.1% polyvinyl alcohol, centrifuged at 440 × g for 5 min, and resuspended in 200 µL PBS containing 0.1% polyvinyl alcohol. Propidium iodide was added at 1:1000 immediately before acquisition for dead-cell exclusion. Viable HSPC-enriched populations were defined as Lin^−^Sca-1⁺c-Kit⁺CD150⁺EPCR⁺.

For Figure S2F, vector was produced in either mouse HSC culture medium^33^ or LVCTM3 using the transfer plasmid pMCB320^35^, encoding a constitutive sgRNA cassette and an mCherry transduction marker, and applied to HSPCs as unconcentrated supernatant. Transduction was quantified by mCherry fluorescence using epifluorescence microscopy and flow cytometry, gating on DAPI^−^ mCherry⁺ cells without HSPC surface phenotyping. HSPCs for this experiment were isolated and cultured as described previously^21,33^, a protocol under which approximately 70% of cells retain a phenotypic HSPC immunophenotype, so mCherry⁺ frequencies are reported for the bulk cultured population rather than for a phenotypically defined HSPC gate.

#### Virus-like particle (VLP) production

VLPs were produced by transient transfection of wild-type HEK293T cells. For comparisons of cargo-loading architecture, 7 × 10⁶ cells were plated per 10 cm dish one day before transfection. For optimized eVLP production, 1.5 × 10⁷ cells were seeded per 15 cm dish in 15 mL medium to give 70–80% confluency at transfection. For serum-free production, dishes were pre-coated with 0.002% poly-L-lysine for 10 min at room temperature and the solution aspirated before plating.

Producer cells were transfected with plasmids encoding VSV-G, Gag-Pol, an sgRNA and the indicated cargo: Gag-ABE8, Gag-3×NES-ABE8, Gag-Cre or Gag-3×NES-Cre. For architecture comparisons in 10 cm dishes, plasmid inputs were normalized on a molar basis at 250 fmol per plasmid, corresponding to 961 ng VSV-G, 1,621 ng Gag-Pol, 580 ng sgRNA and either 1,869 ng Gag-ABE8 or 2,000 ng Gag-3×NES-ABE8, with VSV-G and Gag-Pol held constant across cargo conditions. For optimized production in 15 cm dishes, 19.69 µg total plasmid DNA was used per dish: 2.44 µg VSV-G, 4.24 µg Gag-Pol, 2.94 µg sgRNA and 10.07 µg Gag-3×NES-ABE8.

Plasmid DNA and transfection reagent were each diluted in Opti-MEM, combined, incubated for 10–15 min at room temperature, and added dropwise to producer cells. PEI-MAX was used at a 3:1 mass ratio of PEI-MAX to plasmid DNA; FuGENE HD was used at 3 µL per µg plasmid DNA. Cells were cultured for 3 days before harvest.

Supernatants were clarified by two sequential centrifugations at 2,100 × g for 5 min, with transfer to a fresh tube between spins, filtered through a 0.45 µm filter, and concentrated using 100 kDa molecular-weight-cutoff centrifugal filters to a final volume of approximately 200 µL. The final retentate volume was recorded for each preparation.

#### Reporter cell VLP assays

Functional VLP delivery was assessed in LoxP-tdTomato (Ai14) reporter fibroblasts for Cre-VLP, and in TREE reporter HEK293T cells for ABE8-VLP and eVLP. Cells were plated in 48-well plates at 4.5 × 10⁴ cells/cm² one day before treatment.

VLP input was normalized by structural particle content, quantified using an MuLV p30 Gag capsid antigen ELISA. The maximum applied dose was set at approximately 80% of the lowest ABE8-VLP concentration measured across preparations, so that all architectures could be compared over a common Gag-normalized dose range. Where indicated, Polybrene was added to recipient cells at 7.5–8 µg/mL at the time of VLP treatment. Cells were cultured for 6 days after treatment to allow recombination- or editing-dependent reporter activation, then analyzed by flow cytometry. Functional delivery was quantified as the percentage of tdTomato-positive cells for Cre and ABE8 conditions, and compared across VLP architectures and Gag-normalized doses.

#### Quantification and statistical analysis

All statistical analyses were performed in GraphPad Prism v10.2. Each experiment was performed with three independent biological replicates (n = 3) unless otherwise stated in the figure legend, and individual replicate values are shown where applicable. Data are presented as mean ± SEM, except where mean ± SD is specified in the legend. Comparisons of a single variable across more than two conditions were made by ordinary one-way ANOVA followed by Dunnett’s multiple-comparisons test against the indicated reference condition, or by Šídák’s multiple-comparisons test where a limited set of pairwise comparisons was prespecified. Dose-response experiments with two independent variables were analyzed by ordinary two-way ANOVA followed by Dunnett’s or Šídák’s multiple-comparisons test within each dose, as indicated in the legend. Paired comparisons of two conditions performed within the same biological replicate were analyzed by a paired two-tailed t test; unpaired comparisons of two conditions were analyzed by a two-tailed unpaired Welch’s t test, which does not assume equal variances. Where measurements spanned more than one order of magnitude, including editing efficiencies and Cre-to-ABE8 activity ratios, individual values were log10-transformed before analysis. Reporter-positive percentages normalized to a control condition were expressed relative to that control, defined as 100%. Adjusted P values are reported for multiple-comparisons tests; ns, not significant; *P < 0.05; **P < 0.01; ***P < 0.001; ****P < 0.0001. No samples or replicates were excluded from analysis, and no formal statistical comparisons were performed for panels identified as such in the supplemental figure legends. Flow cytometry gating strategies for all experiments are shown in Figure S3. Sample sizes were not predetermined by power calculation, and experiments were not randomized or blinded. Values of zero were plotted as 0.1% (0.01% in Figures 1D and S1F; 0.05% in Figures S1G and S1H) to permit display on logarithmic axes.

#### Droplet digital PCR

Cre-mediated recombination and ABE8-mediated editing frequencies were quantified at the allele level by ddPCR and compared with reporter-positive percentages measured by flow cytometry from the same samples. ddPCR was performed using a QX200 ddPCR (Bio-Rad) with ddPCR Supermix for Probes (No dUTP), following the manufacturer’s standard recommendations unless otherwise stated. QuantaSoft version 1.6.6.0320 (Bio-Rad) was used for instrument operation and analysis.

For quantification of ABE8-mediated editing, the ddPCR amplicon targeted the integrated TREE reporter cassette rather than an endogenous genomic locus. The TREE cassette was amplified using primer SHP082 (5′-GAGGGCAGAGGAAGTCTTCT-3′) and primer SHP083 (5′-ATGCATGCCCCTCCTGAAC-3′). Allele-specific probe SHProbe004 (5′-caTcaactagtagggccggga-3′) was used to detect unedited alleles, whereas SHProbe005 (5′-caCcaactagtagggccggga-3′) was used to detect ABE-edited alleles. Cre-mediated recombination in Ai14 293T reporter cells was quantified by ddPCR as previously described^38^.

#### Fluorescence microscopy

Reporter expression in transduced or VLP-treated cells was documented using an EVOS FL fluorescence imaging system (ThermoFisher Scientific) with a 10× objective. mNeonGreen and tdTomato fluorescence were acquired using the corresponding fluorescence channels. For each direct comparison, acquisition settings, including objective, illumination intensity, exposure time, and detector settings, were held constant across conditions. Images within each comparison were processed identically, with any brightness or contrast adjustments applied uniformly. Scale bars are indicated in the corresponding figure legends.

#### MuLV Gag quantification

VLP preparations were quantified for structural protein content using the QuickTiter™ MuLV Core Antigen ELISA Kit (Cell Biolabs), which detects MuLV p30 capsid antigen, according to the manufacturer’s instructions. VLP samples were first lysed and inactivated with Triton X-100 by mixing 9 µL of sample with 1 µL Triton X-100 solution and incubating for 30 min at 37 °C. Serial dilutions were then prepared in Triton X-100-containing buffer over a range extending from approximately 1:10 to 1:1,000,000, as required to bring sample absorbance values within the assay’s quantitative range. A recombinant MuLV p30 standard curve spanning 0.313-20 ng/mL, together with a 0 ng/mL blank, was assayed in parallel. Samples and standards were analyzed in duplicate, and absorbance was measured at 450 nm. Gag concentrations calculated from the standard curve were used to normalize functional VLP inputs across cargo and production conditions.

## REFERENCES

1. Naldini, L., Blomer, U., Gallay, P., Ory, D., Mulligan, R., Gage, F.H., Verma, I.M., and Trono, D. (1996). In vivo gene delivery and stable transduction of nondividing cells by a lentiviral vector. Science 272, 263–267. 10.1126/science.272.5259.263.

2. Naldini, L. (2019). Genetic engineering of hematopoiesis: current stage of clinical translation and future perspectives. EMBO molecular medicine 11. 10.15252/emmm.201809958.

3. Giommetti, A., and Papanikolaou, E. (2024). Advancements in Hematopoietic Stem Cell Gene Therapy: A Journey of Progress for Viral Transduction. Cells 13. 10.3390/cells13121039.

4. Banskota, S., Raguram, A., Suh, S., Du, S.W., Davis, J.R., Choi, E.H., Wang, X., Nielsen, S.C., Newby, G.A., Randolph, P.B., et al. (2022). Engineered virus-like particles for efficient in vivo delivery of therapeutic proteins. Cell 185, 250–265 e216. 10.1016/j.cell.2021.12.021.

5. Mangeot, P.E., Risson, V., Fusil, F., Marnef, A., Laurent, E., Blin, J., Mournetas, V., Massourides, E., Sohier, T.J.M., Corbin, A., et al. (2019). Genome editing in primary cells and in vivo using viral-derived Nanoblades loaded with Cas9-sgRNA ribonucleoproteins. Nature communications 10, 45. 10.1038/s41467-018-07845-z.

6. An, M., Raguram, A., Du, S.W., Banskota, S., Davis, J.R., Newby, G.A., Chen, P.Z., Palczewski, K., and Liu, D.R. (2024). Engineered virus-like particles for transient delivery of prime editor ribonucleoprotein complexes in vivo. Nature biotechnology 42, 1526–1537. 10.1038/s41587-023-02078-y.

7. Kaczmarczyk, S.J., Sitaraman, K., Young, H.A., Hughes, S.H., and Chatterjee, D.K. (2011). Protein delivery using engineered virus-like particles. Proceedings of the National Academy of Sciences of the United States of America 108, 16998–17003. 10.1073/pnas.1101874108.

8. Lyu, P., Lu, Z., Cho, S.I., Yadav, M., Yoo, K.W., Atala, A., Kim, J.S., and Lu, B. (2021). Adenine Base Editor Ribonucleoproteins Delivered by Lentivirus-Like Particles Show High On-Target Base Editing and Undetectable RNA Off-Target Activities. CRISPR J 4, 69–81. 10.1089/crispr.2020.0095.

9. Merten, O.W., Hebben, M., and Bovolenta, C. (2016). Production of lentiviral vectors. Mol Ther Methods Clin Dev 3, 16017. 10.1038/mtm.2016.17.

10. Martinez-Molina, E., Chocarro-Wrona, C., Martinez-Moreno, D., Marchal, J.A., and Boulaiz, H. (2020). Large-Scale Production of Lentiviral Vectors: Current Perspectives and Challenges. Pharmaceutics 12. 10.3390/pharmaceutics12111051.

11. Soldi, M., Sergi Sergi, L., Unali, G., Kerzel, T., Cuccovillo, I., Capasso, P., Annoni, A., Biffi, M., Rancoita, P.M.V., Cantore, A., et al. (2020). Laboratory-Scale Lentiviral Vector Production and Purification for Enhanced Ex Vivo and In Vivo Genetic Engineering. Mol Ther Methods Clin Dev 19, 411–425. 10.1016/j.omtm.2020.10.009.

12. Rout-Pitt, N., McCarron, A., McIntyre, C., Parsons, D., and Donnelley, M. (2018). Large-scale production of lentiviral vectors using multilayer cell factories. J Biol Methods 5, e90. 10.14440/jbm.2018.236.

13. Powers, J.M., and Trobridge, G.D. (2013). Effect of fetal bovine serum on foamy and lentiviral vector production. Hum Gene Ther Methods 24, 307–309. 10.1089/hgtb.2013.097.

14. Urzi, O., Olofsson Bagge, R., and Crescitelli, R. (2022). The dark side of foetal bovine serum in extracellular vesicle studies. J Extracell Vesicles 11, e12271. 10.1002/jev2.12271.

15. Lehrich, B.M., Liang, Y., and Fiandaca, M.S. (2021). Foetal bovine serum influence on in vitro extracellular vesicle analyses. J Extracell Vesicles 10, e12061. 10.1002/jev2.12061.

16. Mannerstrom, B., Paananen, R.O., Abu-Shahba, A.G., Moilanen, J., Seppanen-Kaijansinkko, R., and Kaur, S. (2019). Extracellular small non-coding RNA contaminants in fetal bovine serum and serum-free media. Sci Rep 9, 5538. 10.1038/s41598-019-41772-3.

17. Wilkinson, A.C., Ishida, R., Kikuchi, M., Sudo, K., Morita, M., Crisostomo, R.V., Yamamoto, R., Loh, K.M., Nakamura, Y., Watanabe, M., et al. (2019). Long-term ex vivo haematopoietic-stem-cell expansion allows nonconditioned transplantation. Nature 571, 117–121. 10.1038/s41586-019-1244-x.

18. Richter, M.F., Zhao, K.T., Eton, E., Lapinaite, A., Newby, G.A., Thuronyi, B.W., Wilson, C., Koblan, L.W., Zeng, J., Bauer, D.E., et al. (2020). Phage-assisted evolution of an adenine base editor with improved Cas domain compatibility and activity. Nature biotechnology 38, 883–891. 10.1038/s41587-020-0453-z.

19. Ly, D., Jang, H., Goel, A., Singh, A., and Raguram, A. (2026). Genome-wide screening reveals producer-cell modifications that improve virus-like particle production and delivery potency. Nature communications 17. 10.1038/s41467-026-71925-8.

20. Raguram, A., An, M., Chen, P.Z., and Liu, D.R. (2025). Directed evolution of engineered virus-like particles with improved production and transduction efficiencies. Nature biotechnology 43, 1635–1647. 10.1038/s41587-024-02467-x.

21. Meaker, G.A., Nicholls, M., Chahrour, C., Hsu, I., Smith, A., Bozhilov, Y., Leung, M., Vassort, H., Olender, L., Beaven, O., et al. (2025). A genome-wide screen identifies Runx2 as a novel regulator of hematopoietic stem cell expansion and T-cell commitment. Blood 146, 3188–3200. 10.1182/blood.2025029115.

22. Delafosse, L., Xu, P., and Durocher, Y. (2016). Comparative study of polyethylenimines for transient gene expression in mammalian HEK293 and CHO cells. Journal of biotechnology 227, 103–111. 10.1016/j.jbiotec.2016.04.028.

23. Madisen, L., Zwingman, T.A., Sunkin, S.M., Oh, S.W., Zariwala, H.A., Gu, H., Ng, L.L., Palmiter, R.D., Hawrylycz, M.J., Jones, A.R., et al. (2010). A robust and high-throughput Cre reporting and characterization system for the whole mouse brain. Nat Neurosci 13, 133–140. 10.1038/nn.2467.

24. Brookhouser, N., Nguyen, T., Tekel, S.J., Standage-Beier, K., Wang, X., and Brafman, D.A. (2020). A Cas9-mediated adenosine transient reporter enables enrichment of ABE-targeted cells. BMC Biol 18, 193. 10.1186/s12915-020-00929-7.

25. Joung, J., Konermann, S., Gootenberg, J.S., Abudayyeh, O.O., Platt, R.J., Brigham, M.D., Sanjana, N.E., and Zhang, F. (2017). Genome-scale CRISPR-Cas9 knockout and transcriptional activation screening. Nature protocols 12, 828–863. 10.1038/nprot.2017.016.

26. Chen, Y., Ott, C.J., Townsend, K., Subbaiah, P., Aiyar, A., and Miller, W.M. (2009). Cholesterol Supplementation During Production Increases the Infectivity of Retroviral and Lentiviral Vectors Pseudotyped with the Vesicular Stomatitis Virus Glycoprotein (VSV-G). Biochem Eng J 44, 199–207. 10.1016/j.bej.2008.12.004.

27. Gelinas, J.F., Davies, L.A., Gill, D.R., and Hyde, S.C. (2017). Assessment of selected media supplements to improve F/HN lentiviral vector production yields. Sci Rep 7, 10198. 10.1038/s41598-017-07893-3.

28. Holic, N., Frin, S., Seye, A.K., Galy, A., and Fenard, D. (2017). Improvement of De Novo Cholesterol Biosynthesis Efficiently Promotes the Production of Human Immunodeficiency Virus Type 1-Derived Lentiviral Vectors. Hum Gene Ther Methods 28, 67–77. 10.1089/hgtb.2016.150.

29. Perry, C., and Rayat, A. (2021). Lentiviral Vector Bioprocessing. Viruses 13. 10.3390/v13020268.

30. Perry, C., Mujahid, N., Takeuchi, Y., and Rayat, A. (2024). Insights into product and process related challenges of lentiviral vector bioprocessing. Biotechnol Bioeng 121, 2466–2481. 10.1002/bit.28498.

31. Valkama, A.J., Oruetxebarria, I., Lipponen, E.M., Leinonen, H.M., Kayhty, P., Hynynen, H., Turkki, V., Malinen, J., Miinalainen, T., Heikura, T., et al. (2020). Development of Large-Scale Downstream Processing for Lentiviral Vectors. Mol Ther Methods Clin Dev 17, 717–730. 10.1016/j.omtm.2020.03.025.

32. Hamilton, J.R., Chen, E., Perez, B.S., Sandoval Espinoza, C.R., Kang, M.H., Trinidad, M., Ngo, W., and Doudna, J.A. (2024). In vivo human T cell engineering with enveloped delivery vehicles. Nat Biotechnol 42, 1684–1692. 10.1038/s41587-023-02085-z.

33. Igarashi, K.J., Kucinski, I., Chan, Y.Y., Tan, T.K., Khoo, H.M., Kealy, D., Bhadury, J., Hsu, I., Ho, P.Y., Niizuma, K., et al. (2023). Physioxia improves the selectivity of hematopoietic stem cell expansion cultures. Blood Adv. 10.1182/bloodadvances.2023009668.

34. Chu, V.T., Weber, T., Wefers, B., Wurst, W., Sander, S., Rajewsky, K., and Kuhn, R. (2015). Increasing the efficiency of homology-directed repair for CRISPR-Cas9-induced precise gene editing in mammalian cells. Nat Biotechnol 33, 543–548. 10.1038/nbt.3198.

35. Han, K., Jeng, E.E., Hess, G.T., Morgens, D.W., Li, A., and Bassik, M.C. (2017). Synergistic drug combinations for cancer identified in a CRISPR screen for pairwise genetic interactions. Nat Biotechnol 35, 463–474. 10.1038/nbt.3834.

36. Wilkinson, A.C., Ishida, R., Nakauchi, H., and Yamazaki, S. (2020). Long-term ex vivo expansion of mouse hematopoietic stem cells. Nature protocols 15, 628–648. 10.1038/s41596-019-0263-2.

37. Milling, L.E., Markson, S.C., Tjokrosurjo, Q., Derosia, N.M., Streeter, I.S.L., Hickok, G.H., Lemmen, A.M., Nguyen, T.H., Prathima, P., Fithian, W., et al. (2024). Framework for in vivo T cell screens. The Journal of experimental medicine 221. 10.1084/jem.20230699.

38. Suchy, F.P., Nishimura, T., Seki, S., Wilkinson, A.C., Higuchi, M., Hsu, I., Zhang, J., Bhadury, J., and Nakauchi, H. (2022). Streamlined and quantitative detection of chimerism using digital PCR. Sci Rep 12, 10223. 10.1038/s41598-022-14467-5.

