## Supplemental Figures for "A Defined Serum-free Production Medium Enhances Lentiviral Vector Activity and VLP Delivery"

### Figure S1

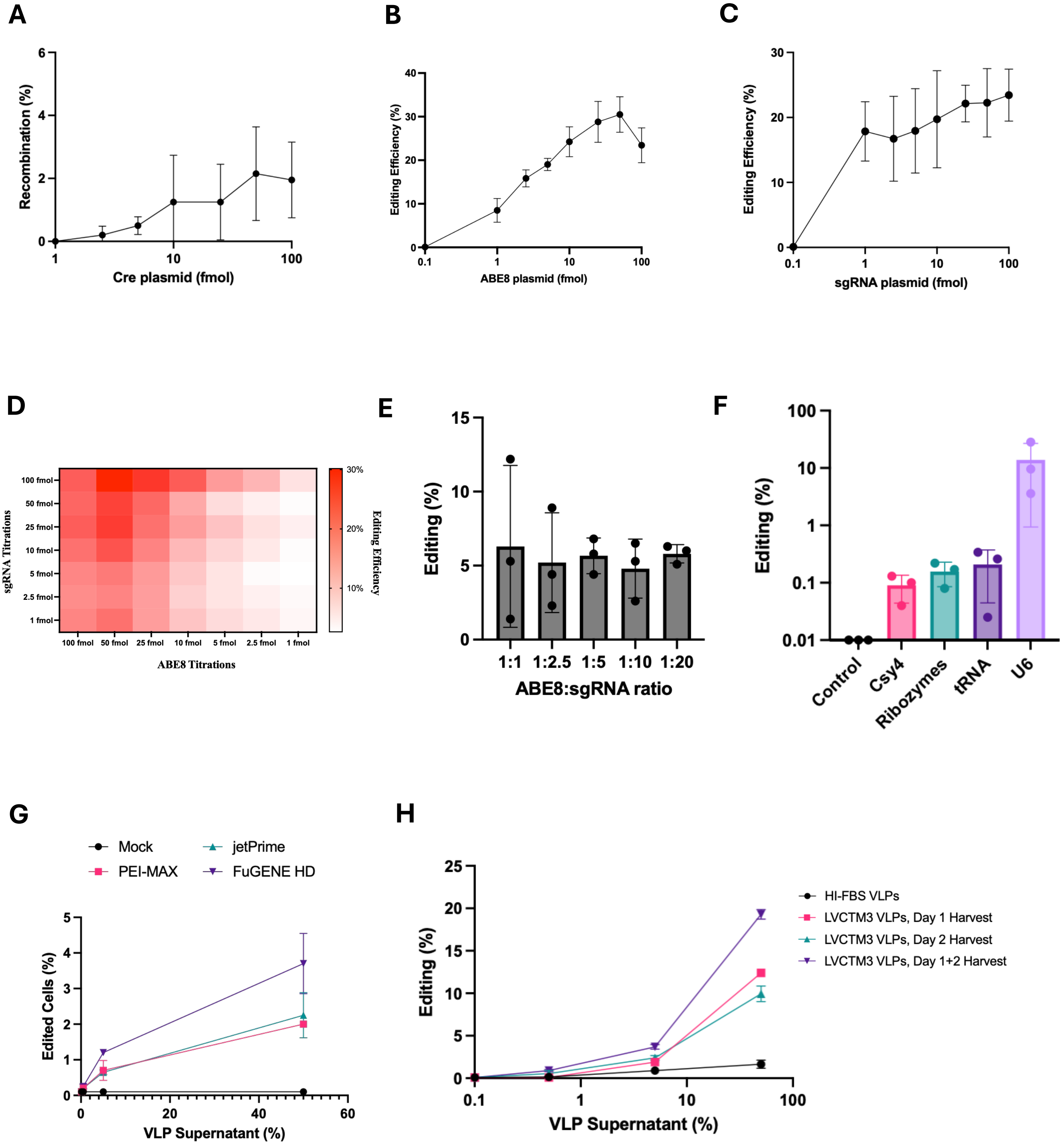

A
Recombination (%)
0 2 4 6
1 10 100
Cre plasmid (fmol)
B
Editing Efficiency (%)
0 10 20 30 40
0.1 1 10 100
ABE8 plasmid (fmol)
C
Editing Efficiency (%)
0 10 20 30
0.1 1 10 100
sgRNA plasmid (fmol)
D
sgRNA Titrations
100 fmol
50 fmol
25 fmol
10 fmol
5 fmol
2.5 fmol
1 fmol
100 fmol 50 fmol 25 fmol 10 fmol 5 fmol 2.5 fmol 1 fmol
ABE8 Titrations
30%
20%
10%
Editing Efficiency
E
Editing (%)
0 5 10 15
1:1 1:2.5 1:5 1:10 1:20
ABE8:sgRNA ratio
F
Editing (%)
0.01 0.1 1 10 100
Control
Csy4
Ribozymes
tRNA
U6
G
Mock
PEI-MAX
jetPrime
FuGENE HD
Edited Cells (%)
0 1 2 3 4 5
0 20 40 60
VLP Supernatant (%)
H
Editing (%)
0 5 10 15 20 25
0.1 1 10 100
VLP Supernatant (%)
HI-FBS VLPs
LVCTM3 VLPs, Day 1 Harvest
LVCTM3 VLPs, Day 2 Harvest
LVCTM3 VLPs, Day 1+2 Harvest

**Figure S1. Supporting characterization of Cre and ABE8 cargo delivery and optimization of ABE8-VLP production, related to Figures 1 and 3.**

**(A)** Cre plasmid dose-response in wild-type HEK293T cells cotransfected with Cre and LoxP-tdTomato (Ai9) reporter plasmids. Increasing amounts of Cre plasmid, ranging from 1 to 100 fmol, were directly transfected, and recombination efficiency was quantified as the percentage of tdTomato-positive cells. $n = 2$.

**(B and C)** Single-plasmid dose-responses in wild-type HEK293T cells cotransfected with the TREE reporter plasmid. Cells were cotransfected with ABE8 and sgRNA plasmids, titrating ABE8 from 0.1 to 100 fmol (B) or sgRNA across the same range (C). Editing efficiency was quantified as the percentage of tdTomato-positive cells. $n = 3$.

**(D)** Matrix titration of ABE8 and sgRNA plasmid amounts during direct cotransfection. Wild-type HEK293T cells were cotransfected with the TREE reporter plasmid and all combinations of 1, 2.5, 5, 10, 25, 50 and 100 fmol of ABE8 and sgRNA plasmids, and editing efficiency was quantified as the percentage of tdTomato-positive cells and displayed as a heatmap. $n = 3$.

**(E)** Effect of the ABE8:sgRNA plasmid ratio during ABE8-VLP production. ABE8-VLPs were produced using ABE8:sgRNA ratios of 1:1, 1:2.5, 1:5, 1:10 and 1:20 and applied to TREE reporter cells using 50% VLP-containing supernatant. Editing efficiency was quantified as the percentage of tdTomato-positive TREE reporter cells. $n = 3$.

**(F)** Comparison of sgRNA expression and processing strategies for eVLP production. Csy4-, ribozyme-, tRNA-, and U6-based sgRNA architectures were evaluated, and functional VLP activity was quantified as the percentage of tdTomato-positive TREE reporter cells following treatment with 50% VLP-containing supernatant. An untreated Control condition is shown for reference. Statistical significance was assessed by ordinary one-way ANOVA followed by Dunnett’s multiple-comparisons test against the U6 condition; no comparison reached significance (Csy4, $P = 0.0746$; ribozymes, $P = 0.0760$; tRNA, $P = 0.0772$). $n = 3$.

**(G)** Comparison of transfection reagents for eVLP production. Producer cells were transfected using PEI-MAX, jetPRIME, or FuGENE HD, and functional VLP output was evaluated across increasing VLP supernatant doses (0.1–50%) by quantifying editing in the percentage of tdTomato-positive TREE reporter cells . A Mock condition is shown as a negative control. $n = 2$.

**(H)** Effect of sequential VLP harvest on eVLP activity. VLPs produced in LVCTM3 were collected as a single collection, as a day 2 collection alone, or pooled from two collections, and compared with VLPs produced under HI-FBS conditions. Editing efficiency was quantified as the percentage of tdTomato-positive TREE reporter HEK293T cells across increasing VLP supernatant doses (0.1–50%). $n = 2$, except the day 2 collection ($n = 1$).

Data are shown as mean ± SD except where $n = 2$ or $n = 1$ is indicated. No statistical comparisons were performed except in (F). See also Figure S3.

### Figure S2

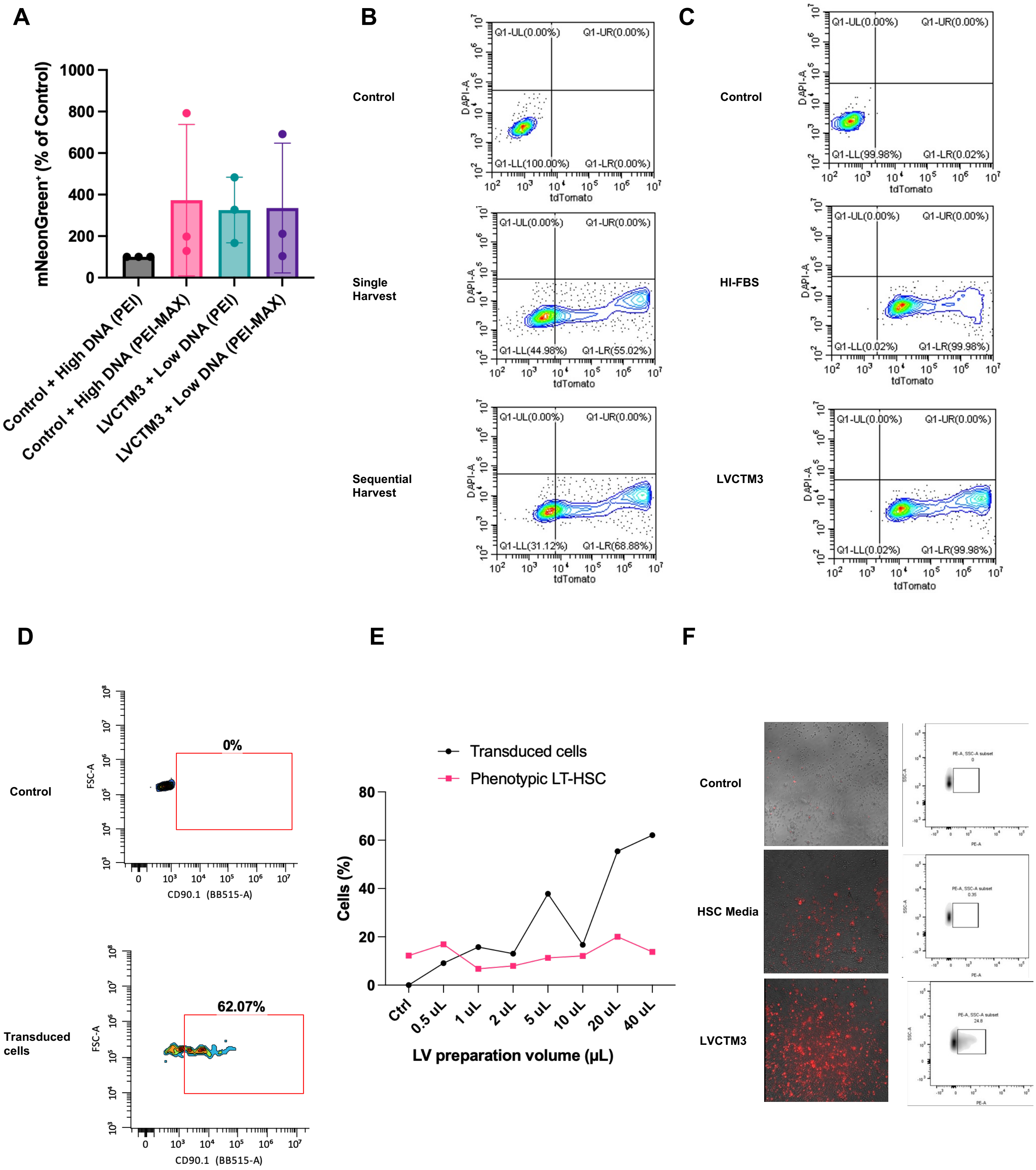

A
mNeonGreen⁺ (% of Control)
1000
800
600
400
200
0
Control + High DNA (PEI)
Control + High DNA (PEI-MAX)
LVCTM3 + Low DNA (PEI)
LVCTM3 + Low DNA (PEI-MAX)
B
Control
Q1-UL(0.00%)
Q1-UR(0.00%)
Q1-LL(100.00%)
Q1-LR(0.00%)
DAPI-A
tdTomato
Single Harvest
Q1-UL(0.00%)
Q1-UR(0.00%)
Q1-LL(44.98%)
Q1-LR(55.02%)
DAPI-A
tdTomato
Sequential Harvest
Q1-UL(0.00%)
Q1-UR(0.00%)
Q1-LL(31.12%)
Q1-LR(68.88%)
DAPI-A
tdTomato
C
Control
Q1-UL(0.00%)
Q1-UR(0.00%)
Q1-LL(99.98%)
Q1-LR(0.02%)
DAPI-A
tdTomato
HI-FBS
Q1-UL(0.00%)
Q1-UR(0.00%)
Q1-LL(0.02%)
Q1-LR(99.98%)
DAPI-A
tdTomato
LVCTM3
Q1-UL(0.00%)
Q1-UR(0.00%)
Q1-LL(0.02%)
Q1-LR(99.98%)
DAPI-A
tdTomato
D
Control
0%
FSC-A
CD90.1 (BB515-A)
Transduced cells
62.07%
FSC-A
CD90.1 (BB515-A)
E
Transduced cells
Phenotypic LT-HSC
Cells (%)
80
60
40
20
0
Ctrl
0.5 uL
1 uL
2 uL
5 uL
10 uL
20 uL
40 uL
LV preparation volume (µL)
F
Control
PE-A, SSC-A subset
0
SSC-A
PE-A
HSC Media
PE-A, SSC-A subset
0.35
SSC-A
PE-A
LVCTM3
PE-A, SSC-A subset
24.8
SSC-A
PE-A

**Figure S2. Supporting optimization and independent validation of LVCTM3-mediated lentiviral production, related to Figure 2.**

**(A)** Comparison of functional lentiviral output under high- and low-DNA transfection conditions. Lentiviral vectors (pJB010) were produced in standard control medium at standard DNA input or in LVCTM3 at 66% reduced DNA input, using either linear PEI or PEI-MAX. Functional reporter delivery was quantified by mNeonGreen reporter transfer and normalized to Control + High DNA (PEI), defined as 100%. No statistical comparisons were performed.

**(B)** Representative flow cytometry histograms comparing tdTomato (pDK007) expression following transduction with lentiviral vectors collected using single or sequential harvest. Single-harvest supernatant was collected once (1 mL) and applied at 100 µL; sequential-harvest supernatant was collected on two consecutive days and pooled (2 mL) and applied at 200 µL, so that each condition was applied as an equal fraction of its own harvest. Both conditions were produced at identical plasmid input. No statistical comparisons were performed.

**(C)** Representative flow cytometry histograms showing tdTomato (pDK007) expression in target cells transduced with equal volumes of unconcentrated lentiviral supernatant produced in LVCTM3 or heat-inactivated FBS-containing medium. The two conditions were produced at different plasmid inputs and PEI-MAX ratios, as detailed in STAR Methods. No statistical comparisons were performed.

**(D)** Representative flow cytometry plots showing lentiviral transduction in primary mouse hematopoietic stem and progenitor cells (HSPCs). Lentiviral vectors were produced in LVCTM3 using a transfer plasmid encoding the Thy1.1 (CD90.1) transduction marker and concentrated 50-fold. Cells were exposed to the indicated vector volumes and analyzed by flow cytometry seven days after transduction. Transduction was assessed by CD90.1 expression in phenotypically defined HSPCs, gated as LSK $CD150^{+}CD48^{-}CD201^{+}$ ($EPCR^{+}$) cells. Representative plots illustrate CD90.1-positive populations within the indicated gates. Ctrl, no vector added. The antibody panel and gating strategy differ from those used for Figure 2 and are described in STAR Methods.

**(E)** Dose titration of LVCTM3-produced lentiviral vector in primary mouse HSPCs, performed independently in a second laboratory. Vector was produced in LVCTM3 using a transfer plasmid encoding a Thy1.1 transduction marker and concentrated 50-fold. Cells were exposed to the indicated volumes and analyzed by flow cytometry seven days after transduction. Transduced cells (black) were quantified as the percentage staining positive for THY1.1/CD90.1, reaching 66% at the highest volume tested; phenotypic long-term HSCs (pink) were quantified as the percentage of viable cells within the $Lin^{-}Sca\text{-}1^{+}c\text{-}Kit^{+}CD150^{+}EPCR^{+}$ gate. Ctrl, no vector added. The antibody panel and gating strategy differ from those used for Figure 2 and are described in STAR Methods. Data are from a single biological replicate; no statistical comparisons were performed.

**(F)** Independent validation of LVCTM3-produced lentiviral functional activity, performed in a third laboratory. Lentiviral vector was produced as described in STAR Methods using the transfer plasmid pMCB320, which encodes a constitutive sgRNA cassette and an mCherry transduction marker. Equal volumes of unconcentrated supernatant produced in mouse HSC culture medium or LVCTM3 were applied to primary mouse HSPCs. Transduction was assessed by mCherry fluorescence using epifluorescence microscopy and flow cytometry, gating on $DAPI^{-}mCherry^{+}$ cells. Representative images and flow cytometry plots are shown. No statistical comparisons were performed.

Summary statistics are shown in (A) only; all other panels show representative data. Data in (A) are mean ± SD from three independent biological replicates. HI-FBS, heat-inactivated fetal bovine serum; LVCTM3, lentivirus collection medium 3; HSC, hematopoietic stem cell; HSPC, hematopoietic stem and progenitor cell. See also Figure S3.

#### A. VLP Gating Strategy (Fig. 1, 3 and S1)

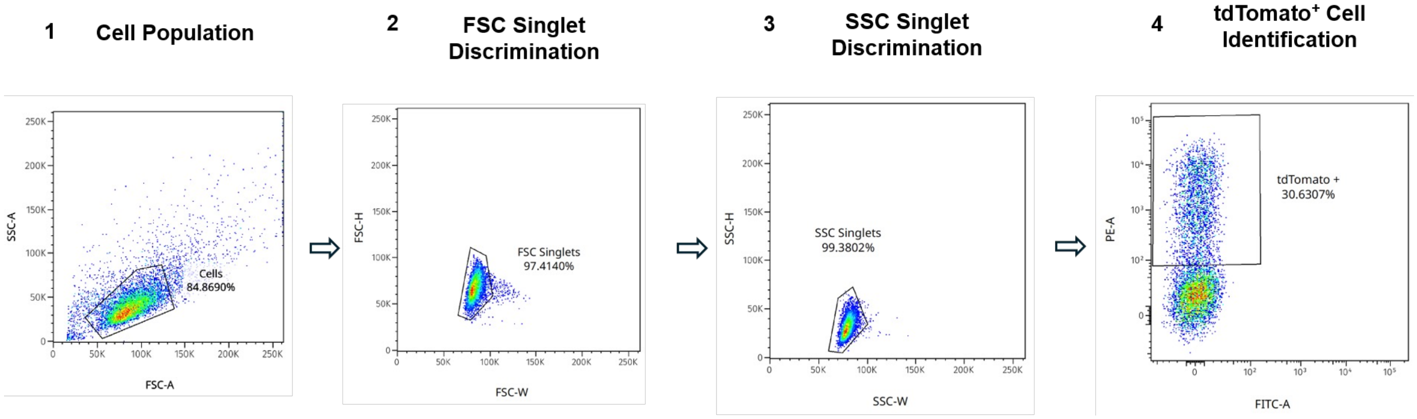



#### B. LVCTM3 Gating Strategy (Fig. S2A and 2A)

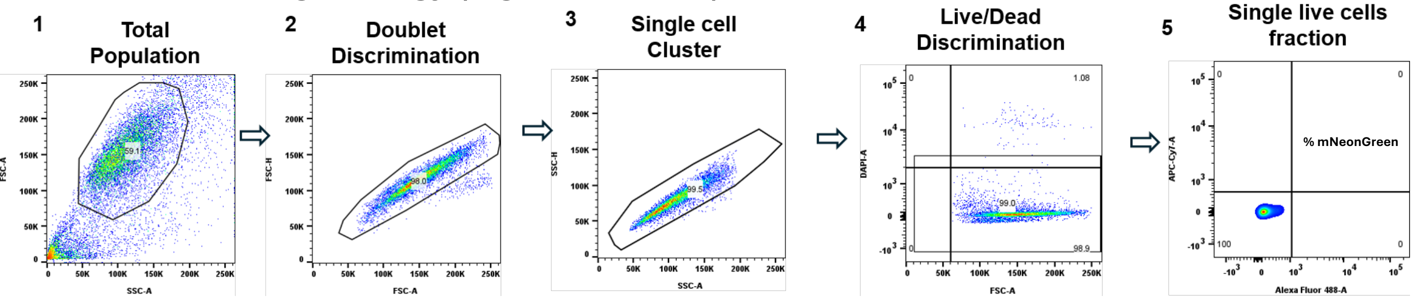



#### C. HSPC Gating Strategy (Fig. 2B-E)

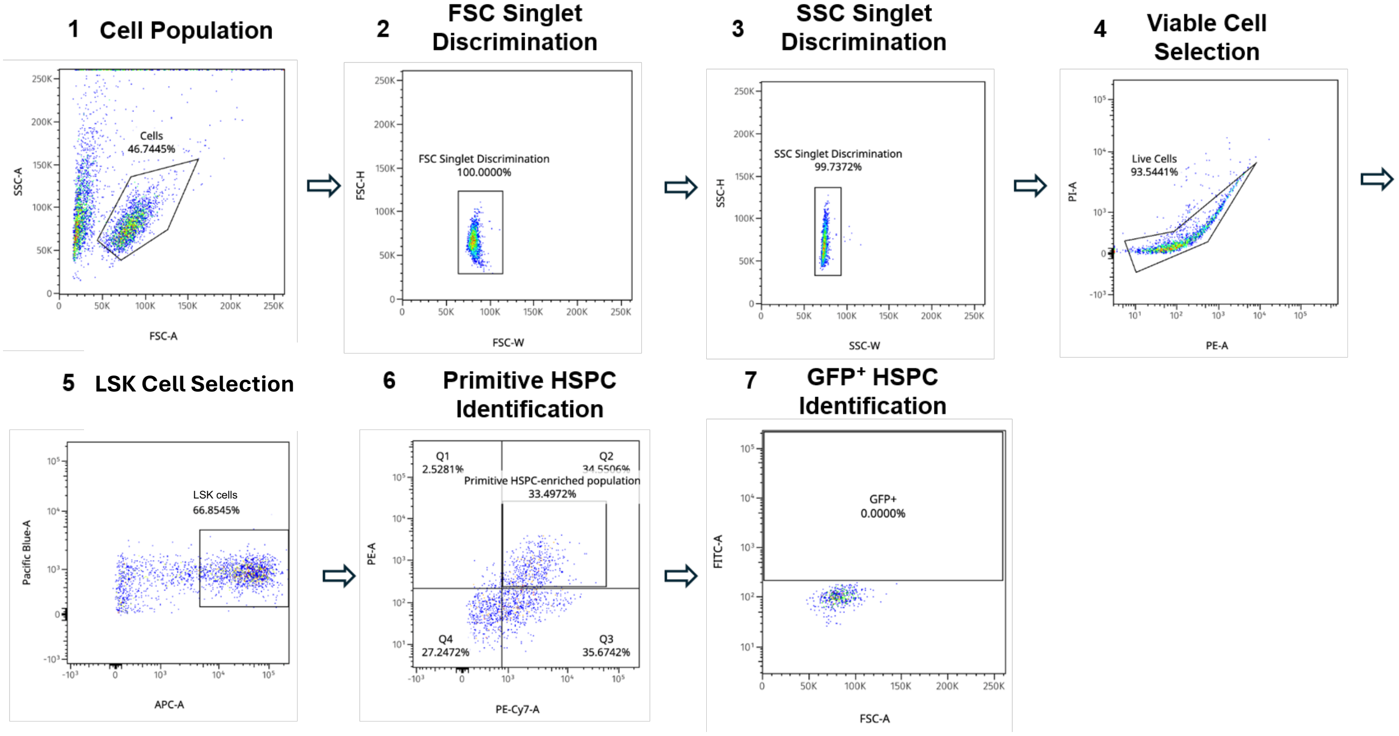

#### D. Gating Strategy for Fig. S2B-C

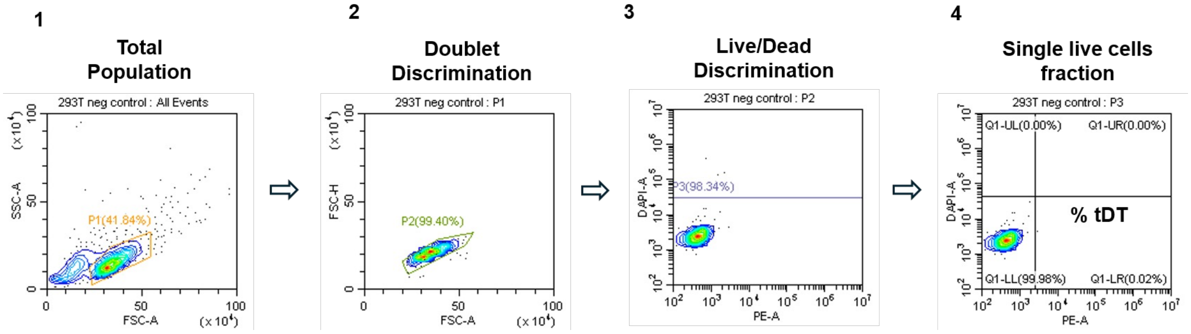


#### E. HSPC Gating Strategy (Fig. S2D-E)

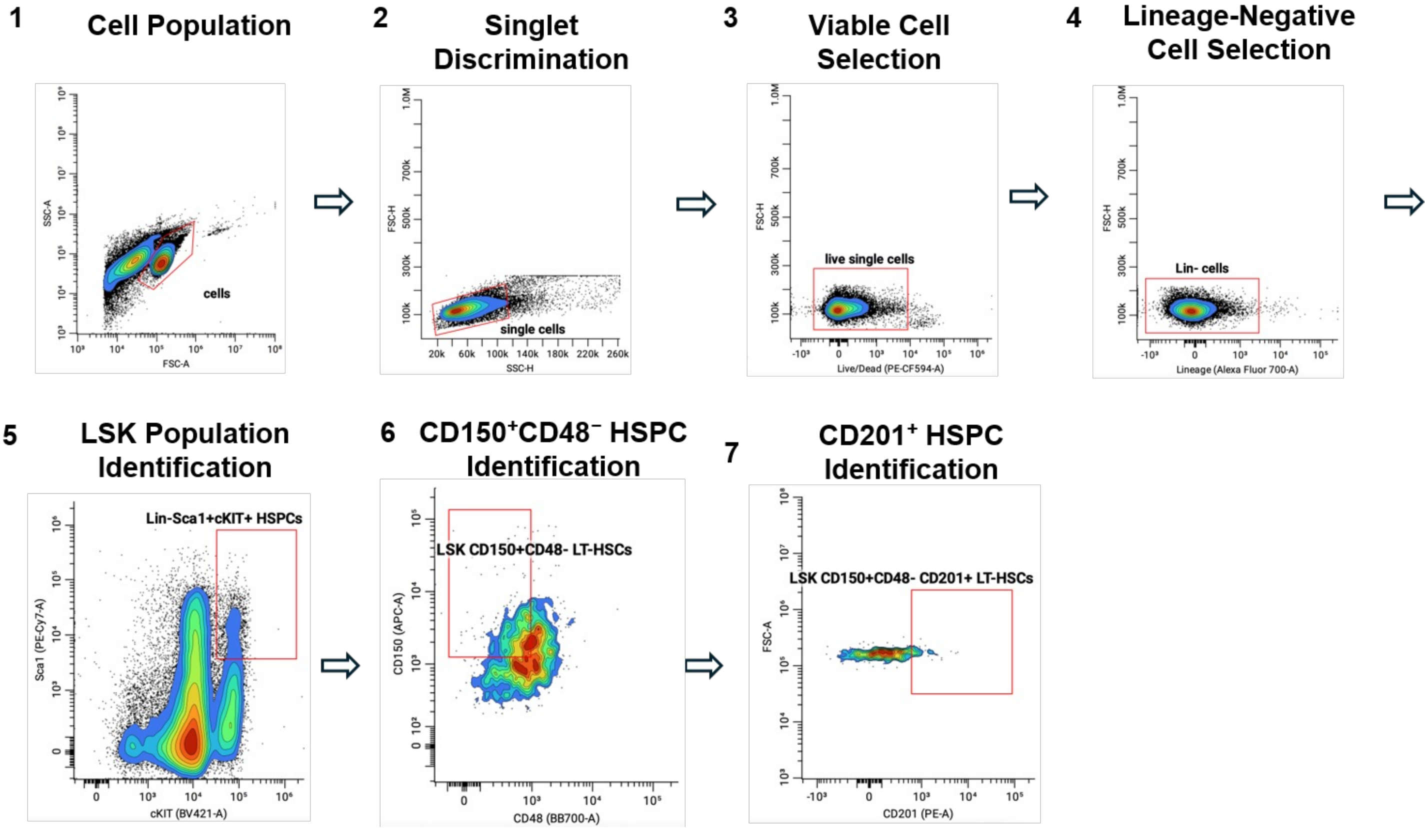


#### F. Gating Strategy (Fig. S2F)

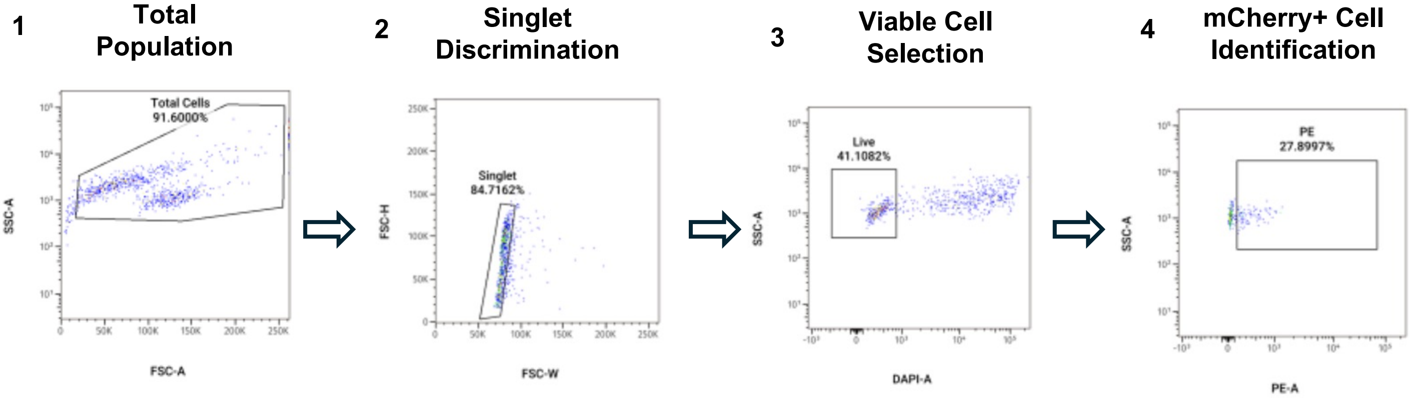

**Figure S3. Flow cytometry gating strategies, related to STAR Methods.**

(A) Gating strategy for VLP-treated reporter cells (Figures 1, 3 and S1). Cre-mediated recombination was assessed in LoxP-tdTomato (Ai14) reporter fibroblasts, and ABE8-mediated editing was assessed in TREE reporter HEK293T cells. Cells were identified by forward and side scatter, followed by sequential FSC-H/FSC-W and SSC-H/SSC-W singlet discrimination, and reporter-positive cells (tdTomato-positive for both Cre and ABE8) were identified on the PE channel against FITC-A to exclude autofluorescent events.

(B) Gating strategy for lentiviral transduction of HEK293T reporter cells (Figures 2A and S2A). Cells were identified by forward and side scatter, followed by FSC-H/FSC-A doublet discrimination and SSC-H/SSC-A single-cell selection. Dead cells were excluded as DAPI-positive events, and mNeonGreen-positive cells were quantified within the live single-cell fraction on the Alexa Fluor 488 channel.

(C) Gating strategy for primary mouse HSPCs (Figures 2B–2E). Cells were identified by forward and side scatter, followed by FSC-H/FSC-W and SSC-H/SSC-W singlet discrimination. Viable cells were selected as propidium iodide-negative events. Lineage-negative cells were selected, and phenotypic HSPCs were identified as $\text{c-Kit}^{+}\text{Sca-1}^{+}\text{CD150}^{+}\text{EPCR}^{+}$ events. mNeonGreen-positive cells were then quantified within the phenotypic HSPC gate on the FITC channel.

(D) Gating strategy for tdTomato reporter transduction in 293T cells (Figures S2B and S2C). Cells were identified by forward and side scatter, followed by FSC-H/FSC-A doublet discrimination. Dead cells were excluded as DAPI-positive events, and tdTomato-positive cells were quantified within the live single-cell fraction on the PE channel. Plots shown are from an untransduced 293T negative control.

(E) Gating strategy for primary mouse HSPCs in the independent validation experiments (Figures S2D and S2E). Cells were identified by forward and side scatter, followed by FSC-H/SSC-H singlet discrimination. Viable cells were selected as Live/Dead-negative events and lineage-negative cells selected on the Lineage channel. The LSK population was identified as $\text{Lin}^{-}\text{Sca-1}^{+}\text{c-Kit}^{+}$, long-term HSCs as LSK $\text{CD150}^{+}\text{CD48}^{-}$, and the final population as LSK $\text{CD150}^{+}\text{CD48}^{-}\text{CD201}^{+}$.

(F) Gating strategy for the third-laboratory validation (Figure S2F). Cells were identified by forward and side scatter, followed by singlet discrimination and exclusion of DAPI-positive dead cells; mCherry-positive cells were quantified within the live single-cell fraction. HSPC surface markers were not included in this panel.

Successive gates are shown from left to right; percentages indicate the proportion of the parent gate.
