## Supplemental Table S2 for "A Defined Serum-free Production Medium Enhances Lentiviral Vector Activity and VLP Delivery"

| **Component** | **Stock** | **LVCTM2** | **LVCTM3** | **Final (LVCTM3)** | **Rationale** |
| --- | --- | --- | --- | --- | --- |
| DMEM, high glucose | — | 44.83 mL | — | — | Basal medium (LVCTM2) |
| DMEM/F12 | — | — | 23.1 mL | 46.2% v/v | Reduced-serum-type base supporting LV production to 48 h after PEI transfection; ^1^ supplies lipid precursors and amino acids |
| RPMI 1640 | — | — | 23.1 mL | 46.2% v/v | Vitamin and nucleotide-precursor profile |
| GlutaMAX | 200 mM | 500 μL | 125 μL | 0.5 mM | Supplemental glutamine; both basal media already contribute ~2 mM |
| Sodium pyruvate | 1 M | 500 μL | — | — | Producer-cell metabolism during collection (LVCTM2) |
| ITS-X | 100× | — | 500 μL | 1× | Insulin, transferrin, selenium and ethanolamine replace serum-derived growth and carrier factors;^1^ ethanolamine is a CDP-ethanolamine pathway substrate for phosphatidylethanolamine, which contributes to the membrane curvature associated with enveloped-particle budding and fusion^2,3^ |
| MEM essential amino acids | 50× | — | 1.0 mL | 1× | Replaces serum-derived free amino acids |
| Sodium propionate | 4.5 M | 50 μL | 50 μL | 4.5 mM | Short-chain fatty acid; enhances transient expression in cultured mammalian cells^4,5^ |
| Sodium butyrate | 800 mM | 125 μL | 125 μL | 2.0 mM | HDAC inhibition relieves transcriptional silencing at viral promoters; dose-dependent titer increase in HEK293^6^ |
| Caffeine | 50 mM | 1.5 mL | 1.5 mL | 1.5 mM | Reported lentiviral titer increase, additive with butyrate for integration-competent vectors^7^ |
| Polyvinyl alcohol | 10% (100 mg/mL) | — | 500 μL | 0.1% w/v | Defined macromolecular substitute for serum albumin; established in serum-free hematopoietic and T-cell culture, removing a source of biological contamination while supporting stem-cell maintenance^8,9^ |
| Heat-inactivated FBS | — | 2.5 mL | — | None | Serum, 5% v/v in LVCTM2; omitted from LVCTM3 |
| **Total volume** |  | **50 mL** | **50 mL** |  |  |

**Footnote:** Volumes are per 50 mL batch. No buffering agent was added to either medium, as mildly acidic harvest conditions increase lentiviral titer two- to threefold and improve particle stability^10^. Where producer cells detached under serum-free conditions, plates were pre-coated with 0.002% poly-L-lysine, a cationic polymer that maintains HEK293 adhesion independently of serum^11^. Neither medium contains β-mercaptoethanol.

**REFERENCES**

1.	Mainzer, C., Barrichello, C., Debret, R., Remoue, N., Sigaudo-Roussel, D., and Sommer, P. (2014). Insulin-transferrin-selenium as an alternative to foetal serum for epidermal equivalents. Int J Cosmet Sci *36*, 427-435. 10.1111/ics.12141.

2.	Vance, J.E., and Tasseva, G. (2013). Formation and function of phosphatidylserine and phosphatidylethanolamine in mammalian cells. Biochimica et biophysica acta *1831*, 543-554. 10.1016/j.bbalip.2012.08.016.

3.	Teissier, E., and Pecheur, E.I. (2007). Lipids as modulators of membrane fusion mediated by viral fusion proteins. Eur Biophys J *36*, 887-899. 10.1007/s00249-007-0201-z.

4.	Vazquez-Lombardi, R., Nevoltris, D., Luthra, A., Schofield, P., Zimmermann, C., and Christ, D. (2018). Transient expression of human antibodies in mammalian cells. Nature protocols *13*, 99-117. 10.1038/nprot.2017.126.

5.	Chun, B.H., Park, S.Y., Chung, N., and Bang, W.G. (2003). Enhanced production of recombinant B-domain deleted factor VIII from Chinese hamster ovary cells by propionic and butyric acids. Biotechnol Lett *25*, 315-319. 10.1023/a:1022301528118.

6.	Gasmi, M., Glynn, J., Jin, M.J., Jolly, D.J., Yee, J.K., and Chen, S.T. (1999). Requirements for efficient production and transduction of human immunodeficiency virus type 1-based vectors. Journal of virology *73*, 1828-1834. 10.1128/JVI.73.3.1828-1834.1999.

7.	Ellis, B.L., Potts, P.R., and Porteus, M.H. (2011). Creating higher titer lentivirus with caffeine. Hum Gene Ther *22*, 93-100. 10.1089/hum.2010.068.

8.	Wilkinson, A.C., Ishida, R., Kikuchi, M., Sudo, K., Morita, M., Crisostomo, R.V., Yamamoto, R., Loh, K.M., Nakamura, Y., Watanabe, M., et al. (2019). Long-term ex vivo haematopoietic-stem-cell expansion allows nonconditioned transplantation. Nature *571*, 117-121. 10.1038/s41586-019-1244-x.

9.	Nishimura, T., Hsu, I., Martinez-Krams, D.C., Nakauchi, Y., Majeti, R., Yamazaki, S., Nakauchi, H., and Wilkinson, A.C. (2019). Use of polyvinyl alcohol for chimeric antigen receptor T-cell expansion. Exp Hematol *80*, 16-20. 10.1016/j.exphem.2019.11.007.

10.	Holic, N., Seye, A.K., Majdoul, S., Martin, S., Merten, O.W., Galy, A., and Fenard, D. (2014). Influence of mildly acidic pH conditions on the production of lentiviral and retroviral vectors. Hum Gene Ther Clin Dev *25*, 178-185. 10.1089/humc.2014.027.

11.	Faussner, A., Deininger, M.M., Weber, C., and Steffens, S. (2022). Direct addition of poly-lysine or poly-ethylenimine to the medium: A simple alternative to plate pre-coating. PloS one *17*, e0260173. 10.1371/journal.pone.0260173.
